# Heterologous expression of the wheat wall-associated kinase-like protein, Stb6, in *Nicotiana benthamiana* allows analysis of immune activation

**DOI:** 10.64898/2026.12.08.772428

**Authors:** E Thynne, J Savajols, L Florez, M Faroux, L Pachinger, C Saintenac, EH Stukenbrock

## Abstract

*Zymoseptoria tritici* is an economically important fungal pathogen of wheat as the causal agent of the disease, Septoria tritici blotch (STB). The first cloned wheat *Stb* resistance gene, *Stb6*, encodes a wall-associated kinase, which provides resistance against *Z. tritici* individuals expressing the avirulent alleles of the effector, AvrStb6. In recent years, genes encoding virulent mutants of AvrStb6 have been selected for among populations, broadly overcoming resistance. A lofty future goal would be engineering Stb6 to enable recognition of these resistance breakthrough mutants; however, our current understanding of Stb6-AvrStb6 is far too poorly developed for such an effort to begin. To assist more fundamental research into Stb6-AvrStb6 interactions, herein, we describe an approach to screen Stb6-AvrStb6-induced cell-death, via Agrobacterium-mediated, transient expression in *Nicotiana benthamiana*. Initially, we observed that expression of Stb6 alone in *N. benthamiana* resulted in a low-level of dose-dependent cell-death. However, we were able to separate the weak background cell-death from a much stronger AvrStb6-triggered cell-death. We expressed an Stb6 allele from the wheat cultivar, Courtot, with a kinase catalytic domain mutation (I447N). This allele’s mutation inhibited both auto-active cell-death, and AvrStb6 induced cell-death, indicating that the kinase activity is required for cell-death signalling. Further, we assessed the ability of short tags (N-terminal and C-terminal) to be used on AvrStb6 but found these to inhibit recognition. This heterologous expression assay in *N. benthamiana* allowed specific recognition of an avirulent isoform of AvrStb6 by Stb6 and offers a powerful new approach to investigate immune activation of wheat WAKs.

## Introduction

Septoria tritici blotch (STB), caused by *Zymoseptoria tritici*, is one of the most devastating fungal diseases of wheat (Torriani et al. 2015; Fones and Gurr 2015). More than 20 distinct major genetic loci associated with STB resistance have been described among international wheat accessions (Langlands-Perry et al. 2022; Ouaja et al. 2025; Brown et al. 2015; Yang et al. 2018); however, only three specific *Stb* resistance genes have been cloned (Saintenac et al. 2021, 2018; Hafeez et al. 2025). The first cloned, *Stb6,* encodes a wall-associated kinase-like (WAKL) (Saintenac et al. 2018), which recognises the effector, AvrStb6 (Zhong et al. 2017). WAKs and WAKLs, combined, are a subclass of receptor-like kinases; i.e., they are cell-surface receptors with an extracellular sensor domain, a transmembrane domain, and an intracellular signalling domain. These receptors have been described to play roles recognising released fragments of oligogalacturonides (OGs) from cell-wall pectin, via direct interaction (Decreux and Messiaen 2005; Brutus et al. 2010; Decreux et al. 2006). However, the importance of this activity has recently been challenged in *Arabidopsis thaliana* WAKs, which were disproven as the plant’s primary OG receptors (Herold et al. 2025). One other important role of WAKs is in effector recognition, leading to disease resistance or susceptibility. Examples include the WAKLs, RLM4, RLM7, and RLM9 from *Brassica napus*, which confer resistance against a different Dothideomycete fungal pathogen, *Leptosphaeria maculans* (expressing AvrLm4-7, AvrLm,7, and AvrLm5-9, respectively) (Larkan et al. 2020; Haddadi et al. 2022). A wheat WAK, Snn1, recognises an effector, SnTox1, from a further Dothideomycete fungus, *Parastagonospora nodorum*; however, this is a necrotrophic pathogen and SnTox1 recognition leads to susceptibility (Shi et al. 2016). For additional examples of monocot WAKs that play roles in plant-pathogen interactions, see the review by *Stephens* et al (Stephens et al. 2022). However, although WAK(L)/effector pairs are described, the specific molecular interactions and how they signal for resistance/susceptibility remain poorly understood.

At the population level, *Z. tritici* is extremely dynamic and, even in a single wheat field, the *Z. tritici* allele haplotype complement can be highly varied among individuals (Tobian Herreno et al. 2025; Suffert et al. 2024; McDonald et al. 2022). Accordingly, the resistance mediated by *Stb6* has been overcome due to selection in *Z. tritici* populations among individuals for *AvrStb6* alleles with mutations that allow for evasion of recognition (escape mutants) (Stephens et al. 2021a; Sampaio et al. 2025). Large scale population studies have been performed that describe the AvrStb6 haplotype frequency, and combined with infection assays, this data has been used to highlight haplotypes that are avirulent, partially avirulent, and virulent (Stephens et al. 2021a; Sampaio et al. 2025; Brunner and McDonald 2018). However, despite an abundance of population and genomic data, the underlying mechanisms of Stb6-AvrStb6 recognition are currently not well understood. Similarly, RNA-seq has been used to begin describing the transcriptional responses to Stb6-activation (Alassimone et al. 2024); however, the receptor’s downstream defence signalling partners and pathways are not known.

We predict that new tools and methods to study this effector-receptor interaction will assist in future studies to better understand their interaction dynamics. To help achieve these goals, herein, we describe methods to screen and assay AvrStb6-Stb6-triggered responses, via transient expression in *Nicotiana benthamiana. N. benthamiana* is a very useful model organism for screening effector activity and effector-receptor interactions and has been used for assessing cell-death induction when immune receptors are co-expressed with their cognate effectors. When transiently expressed alone, we observed that Stb6 induces a low-level of auto-active cell-death (dependent on *Agrobacterium* OD600 value). However, we were able to tease apart this auto-active response from a stronger cell-death response when co-expressed with AvrStb6. This screening method proved to be specific and robust (comparable to the control receptor-effector pair, Cf-4 and Avr4 (Van der Hoorn et al. 2000)), and so will be a useful tool for dissecting specific elements of the Stb6-AvrStb6 interaction, in future studies.

## Materials and methods

**Note:** this was a collaborative project between researchers at Christian-Albrechts University/MPI-Plön/The University of Oxford (research unit 1) and Université Clermont Auvergne/INRAE (research unit 2). Both research units were studying this topic and pooled research. Accordingly, some equipment and conditions varied. This also resulted in different analyses and results output formats. These differences are acknowledged, where relevant, in the *Materials and methods* and in the figure legends.

### Gene cloning and plasmids

Research unit 1: DNA sequences for the wheat Stb6 gene, and the *Z. tritici* AvrStb6-1E4 (with an *N. benthamiana* PR-1 and C-terminal stop codon) allele were synthesised by TWIST Biosciences (San Fransico, California, USA). Each of the gene fragments were synthesised with overhangs compatible with BsaI binding sites, for Golden-gate cloning into vector plasmids, pICSL22011 and pICSL22010 (Supplementary Files). These plasmids were kindly provided by Mark Youles (SynBio, TSL, UK). pICSL22011 provides a C-terminal His-FLAG tag to the ligated sequence (when no C-terminal stop codon is present in frame). pICSL22010 provides a C-terminal GFP tag to the ligated sequences (when no C-terminal stop codon is present in frame). For the negative control GFP expressed with a C-terminal HF tag (GFP-HF), the GFP was cloned from plasmid pICS22010 with Golden-gate compatible overhang sequences, for BsaI-mediated cloning into pICS22011. Each of the cloning assays was performed using the one-pot Golden-gate cloning method, with BsaI. Cloning products were transformed for selection and amplification to chemically competent *Escherichia coli* Dh5α cells, via heat shock transformation. Each plasmid was sequenced by Eurofins Genomics (Ebersberg, Germany). All gene fragments and are included in *Supplementary Table 1*. Cf-4 with a C-terminal GFP tag, in plasmid pJK227, and Avr4 with no tag, in plasmid pJK143, were kindly provided by Dr Jiorgos Kourelis (Imperial College London).

Research unit 2: *Stb6* CDS sequences from Chinese Spring (allele-1: from the pRRes14_RR.001_65 plasmid(Saintenac et al. 2018)) and from Courtot (allele-3: synthesised by GenScript) were cloned by Gateway^TM^ Cloning in pK7FWG2 (Karimi et al. 2002). The cloning of theses CDS with native signal peptide and without the C-terminal stop codon in pK7FWG2 provide STB6::GFP fusion under 35S promoter. CDS sequences of *Z. tritici* AvrStb6 I01 (from 1E4 strain, GenBank: MG018996.1), I13 (Stephens et al. 2021b) (GenBank: MT856845.1) and I05 (from 1A5 strain, GenBank: LT882680.1), were synthesised (by GenScript or TWIST) with BsaI cloning site with PR-1 signal peptide (codon optimised for expression in *Nicotiana benthamiana*) in pICL22011. Each allele was cloned with a 6-histidine tag at the C-terminus and a stop codon, except for allele I01, which was also cloned with an HF tag at the C-terminus and a 6-histidine tag at the N-terminus. Cloning products were transformed for selection and amplification to electro-competent *Escherichia coli* TOP10 cells (Invitrogen™) via electroporation transformation. Each plasmid was sequenced by Eurofins Genomics (Ebersberg, Germany). All gene fragments and primer sequences are included in *Supplementary Table 1*.

### Nicotiana benthamiana growing conditions

#### Research unit 1

*Nicotiana benthamiana* plants were grown in a controlled environment growth chamber, at 23°C with 16 hours of light (80 μmol/m^2^s) and 8 hours dark for 4-8 weeks.

#### Research unit 2

*N. benthamiana* plants were grown for three weeks in a substrate composed of 50% blond peat and 50% brown peat (Humustar soil, NPK 14-16-18, SARL Activert, Riom, France) in a growth cabinet (Sanyo, model MLR-350H) under a 16 h light regime at 23°C. Plants were then transferred to 1 L pots containing the same substrate and maintained in a growth chamber under a 12 h photoperiod with LED lighting (VEGELED Horticulture Profiles, EOS Series) until agroinfiltration.

### Transient expression and VIGS in *Nicotiana benthamiana*

Gene plasmids were transformed into electrocompetent *Agrobacterium tumafaciens,* strain EHA105, cells via electroporation transformation. Transformed cells were grown on solid dYT agar media plates, with kanamycin (kan) and rifampicin (rif) selection, for two days, at 28°C. Prior to agroinfiltration into *N. benthamiana,* each of the construct-containing *Agrobacterium*-transformants were re-streaked onto solid dYT agar media plates, kan and rif selection, overnight, at 28°Celcius. The following day, agrobacterium cultures were independently scraped and resuspended in infiltration buffer (IB) (IB: 10 mM MgCl2-MES, 150uM acetosyringone), for incubation at room temperature for 1h. After 1h, the OD600 of each sample was measured, and diluted to the final concentration required. For each of the co-expression assays (e.g. co-expression of effectors with Stb6 or Cf-4), each of the samples were combined with an individual final OD600 of 0.3 (e.g., AvrStb6 (0.3) + Stb6 (0.3)). For Fig. 3 and Fig. 4D, *Agrobacterium* assays were performed as: A single colony is inoculated into a 3 mL pre-culture of liquid LB media (two days, 28°C, 180 RPM) before being inoculated into a 25-ml culture (16 hours, 28°C, 180 RPM). The following day, agrobacterium cultures were independently centrifuged (3,400 g for 10 minutes) and resuspended in infiltration buffer (IB) (IB: 10 mM MgCl2-MES, 150 µM acetosyringone). The OD_600_ of each sample was measured and diluted to the final concentration required. For each co-expression assay, equal volumes of cell suspensions at OD₆₀₀ = 0.6 (AvrStb6 constructs) and OD₆₀₀ = 0.1 (Stb6 constructs) were mixed, resulting in final OD₆₀₀ values of 0.3 and 0.05, respectively. Assays were carried out on five- to six-week-old *N. benthamiana* leaves. *Agrobacterium* samples in final concentration, were agrofiltrated into *N. benthamiana* leaves using a needless 1 ml syringe.

Virally-induced gene silencing (VIGS), using tobacco rattle virus (TRV) was performed as described by *Postma et al.* 2016, with modifications to OD600 values: TRV-RNA1 (TRV1) was co-infiltrated into two-week-old plants with TRV-RNA2 (TRV2) (GFP-, Sobir1-, and BAK1-silencing TRV2 constructs, independently provided by Jack Rhodes and by Isabelle Saur), both in GV3101, at OD600 0.4 final concentration (Postma et al. 2016). Receptor/effector infiltrations were performed as above for WT treatments, in six-to-eight-week-old plants.

### Leaf imaging and cell-death fluorescence measurements and analysis

#### Research unit 1

Cell-death and GFP fluorescence of infiltrated leaves were visualised using an Amersham Typhoon (Cytiva Life Sciences, Massachusetts, USA). Cell-death was measured using the Cy5 emission filter (635) (reduction in redlight fluorescence in cell-death tissue) and GFP fluorescence with the Cy2 emission filter (525 nm). Comparative cell-death between leaf spots, imaged using the Cy5 emission filter, were analysed in ImageJ (Schneider et al. 2012) using the methods described in detail for measuring and comparing cell-death in *N. benthamiana* leaves by *Xi et al.* (Xi et al. 2021). Statistical analyses were performed in R v4.6.2 and RStudio 2026.11.0. Data were visualised with *ggplot2*. Significance between treatments was tested with pairwise Wilcoxon tests with the *rstatix* v1.1.0 R package, and p-values adjusted based on Benjamini-Hochberg method. The resulting images and data-analysis were used in *Figures*: *S1c, 2c, S2, 4a,b,c*

#### Research unit 2

Cell-death fluorescence of infiltrated leaves was visualised using a Bio-Rad (Hercules, California, USA) ChemiDoc system, and analysed using Bio-Rad’s Image Lab processing software, according to the methods described by *Landeo Villanueva et al.* (Landeo Villanueva et al. 2021). Significant differences between combinations were assessed using the Wilcoxon test (BH correction) The resulting images and data-analysis were used in *Figures: 1, 3, and 4d,e*.

### Protein extraction and Western blot analysis

For Western blot analysis, infiltration spots (approximately 2.5 cm in diameter) were cut from expressing leaves (infiltration spots from four leaves combined). The combined four infiltration spots were ground with a mortar and pestle, in liquid nitrogen. Ground leaf material was added to a 1.5ml Eppendorf tube, and 800μl of extraction buffer (1.2g PVPP, 60μL 1M DTT, 600uL Protease inhibitor cocktail, 120uL IPEGAL, GTEN buffer (10% glycerol, 25 mM Tris pH 7.5, 1 mM EDTA, 150 mM NaCl) up to 60ml) (extraction buffer recipe provided by Adeline Harant, the Sainsbury Laboratory, Norwich, U.K.) added and vortexed. Tubes were agitated at 4°Celcius for 30 minutes, and then centrifuged at 4°Celcius, 17,000 PRM for 5 minutes. Extract was filtered through a 0.22 μm filter attached to a 5ml syringe. 100μl of sample was taken as “input” and 20μl of GFP-Trap Agarose (ChromoTek, Planegg-Martinsried, Germany) (equilibrated in immunoprecipitation (IP) buffer (100ml GTEN + 300μl IGEPAL) to the remaining extract in a 1.5ml Eppendorf tube. Tubes were left on a rotation platform over-night at 4°Celcius. Samples were subsequently centrifuged at 800 RPM for 1 minute. Supernatant was removed and agarose resuspended in IP buffer (repeated four times). After final centrifugation, all but 100μl was removed. A five-times SDS loading dye buffer (with mercaptoethanol) was added to all samples (including input) tubes (20μl), and the samples were boiled for 5 minutes at 95°Celcius. 15ul of each of the samples were loaded into 15 well, pre-cast SDS-page gels (8-12% gradient) (BioRad, California, USA), alongside a PageRuler Prestained Protein Ladder (Thermo Scientific, Massachusetts, USA) Subsequent to electrophoresis, protein was transferred to PVDF membranes for antibody binding. Mouse anti-GFP (Merck, Darmstadt, Germany) was used for the primary antibody binding. Goat anti-mouse antibodies (Merck, Darmstadt, Germany) with a conjugated alkaline phosphatase were used for the secondary antibody binding. Colorimetric visualisation was performed using BCIP/NBT reagent (Merck, Darmstadt, Germany) and membrane blot was left for 40 minutes to develop.

## Results

### Stb6 signals an auto-active cell-death response in *Nicotiana benthamiana* leaves

*Agrobacterium*-mediated transformation was used to express Stb6 with a C-terminal GFP-tag, in leaves of five-to-eight-week-old *Nicotiana benthamiana* plants (Fig. 1). Into these leaves, we infiltrated: 1) infiltration buffer; 2) Stb6:GFP, OD600 0.05; 3) Stb6:GFP, OD600 0.1; 4) Stb6:GFP, OD600 0.3; 5) Stb6:GFP, OD600 1. Three days post infiltration (DPI), we examine the infiltration spots for signs of auto-activity. Each of the Stb6:GFP spots induced an auto-active cell-death response; however, the response appeared dose-dependent, with higher levels of cell-death in OD600 0.3 and then OD600 1 (Figure 1). These results are consistent with results previously described for Stb6 expressed alone in *N. benthamiana* (Stephens 2022). We also observed similar results while expressing Stb6:HF, with reduced auto-activity observed in older, mature leaves (Supp. Fig. 1a,b,c). Based on these observations, we hypothesise that we can use older, mature leaves with lower OD600 values of *Agrobacterium* (0.05 – 0.3) to assess whether we can tease apart an auto-active Stb6 phenotype from a possible AvrStb6-triggered phenotype.

**Figure 1:**
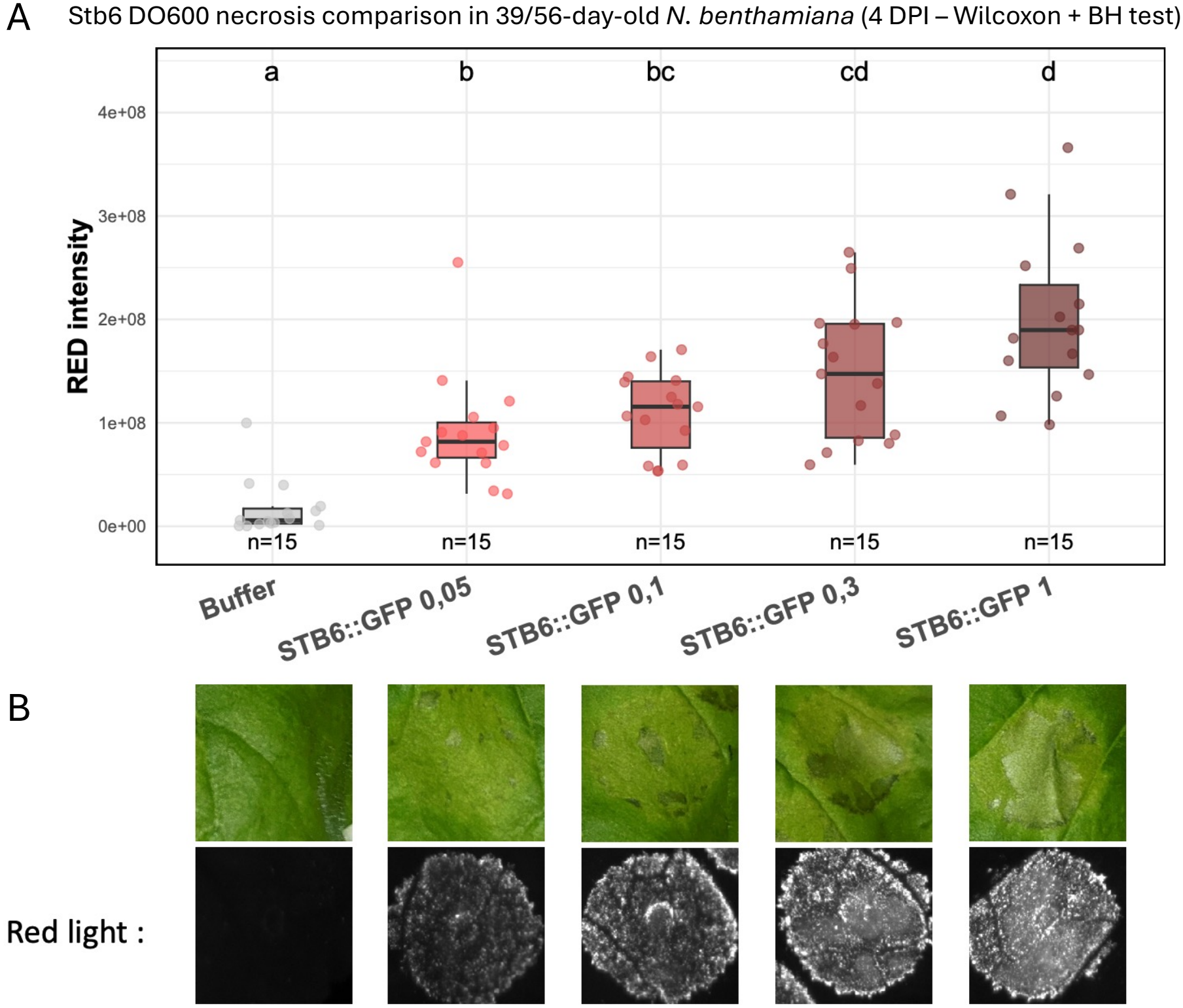
Expression of Stb6:GFP in *Nicotiana benthamiana* results in an auto-active cell death signalling phenotype. (A) Inoculum concentrations of Agrobacterium carrying the STB6::GFP construct were prepared by diluting the inoculum in the infiltration buffer to an OD₆₀₀ of 0.05, 0.1, 0.3 and 1. Induced cell death was quantified by measuring background-corrected red fluorescence in the leaves 4 days after agro-infiltration. The points represent individual measurements from independent infiltration sites (n = 15). **Increases in “RED intensity” signify increased cell-death**. Significant differences between combinations were assessed using the Wilcoxon test (BH correction). Representative of RGB and red fluorescence images for each condition were represented. The experiment was performed twice with equivalent results.

### AvrStb6 activated Stb6 immune responses are stronger than the baseline auto-activity of Stb6

We aimed to assess whether we can observe AvrStb6(1E4) (avirulent allele of AvrStb6) activation of Stb6, beyond the basal level of Stb6 auto-active signalling. We used broad, mature *N. benthamiana* leaves for best resulting cell-death phenotypes (no crinkled immature leaves, five- to-eight-week-old *N. benthamiana* leaves). As controls we used tomato RLP receptor, Cf-4 and its cognate effector, Avr4, from *Cladosporium fulvum*, which signal for a cell-death response when co-expressed. For each *Agrobacterium* sample (effector/receptor/control) we used an OD600 value of 0.3. On one side of a leaf, we independently expressed each of Cf-4, Stb6, Avr4, and AvrStb6(1E4). On the other side of the leaf we expressed: Avr4 + Cf-4; AvrStb6(1E4) + Cf-4; Avr4 + Stb6; and AvrStb6 + Stb6. These assays were performed independently with either Stb6:HF (Fig. 2a) and Stb6:GFP (Fig. 2b). Three days post infiltration (3DPI), no significant cell-death was observed in leaf spots expressing Cf-4, Avr4, or AvrStb6(1E4). Leaf spots expressing Stb6 displayed a low cell of auto-active cell-death. Avr4 co-expressed with Cf-4 resulted in a strong cell-death response, whereas AvrStb6(1E4) co-expression with Cf-4 did not result in significant cell-death (Fig. 2a,b). Avr4 co-expressed with Stb6 did not result in a cell-death level above Stb6 expressed alone; however, AvrStb6(1E4) expressed with Stb6 resulted in an enhanced cell-death response. (Fig. 2a). These results were repeated (using Stb6:HF) and quantified using redlight laser scanning and measuring redlight fluorescence, which was significantly decreased due to the increased cell-death in samples expressing the Cf-4 + Avr4 control and in samples expressing Stb6 + AvrStb6 (Fig. 2c).

**Figure 2:**
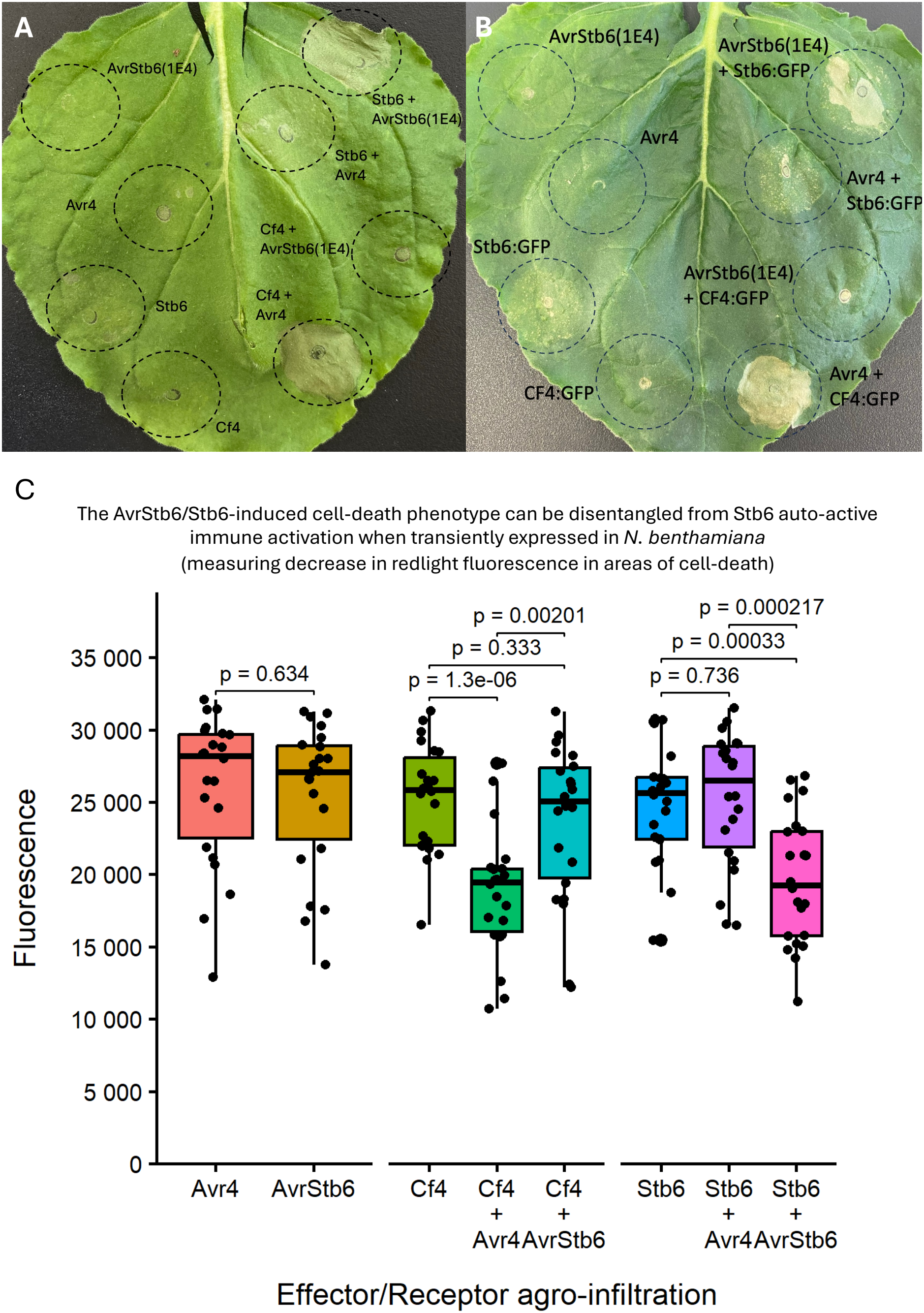
AvrStb6 triggers an Stb6-specific cell-death response when co-expressed in *N. benthamiana*. (A) Effectors Avr4 (*Cladosporium fulvum*), AvrStb6(1E4) (*Zymoseptoria tritici*), co-expressed with the tomato receptor-like protein, Cf-4, or co-expressed with the Stb6:HF. OD600 of 0.3 used for each effector/receptor/control agrobacterium sample. (B) Effectors Avr4 (*Cladosporium fulvum*), AvrStb6(1E4) (*Zymoseptoria tritici*), co-expressed with the tomato receptor-like protein, Cf-4, or co-expressed with the Stb6:GFP. OD600 of 0.3 used for each effector/receptor/control agrobacterium sample. A boxplot depicting the redlight fluorescence measurements for different *Agrobacterium* infiltration treatments of receptors/effectors (n = 22). **A decrease in “Fluorescence” signifies a decrease in redlight fluorescence and, therefore, an increase in cell-death.** Both Cf-4 + Avr4 (cell-death induction control) and Stb6:HF + AvrStb6(1E4) each have significantly decreased redlight fluorescence levels compared to the other treatments, demonstrative of higher levels of cell-death induction.

### His-tagged and virulent alleles of AvrStb6 exhibit decreased Stb6-mediated recognition

The effect of tagged AvrStb6 protein on the induction of the Stb6-mediated immune response was also assessed. The avirulent isoform 1 of AvrStb6, from strain 1E4 (AvrStb6(1E40)) was fused either to a short His tag at the N- or C-terminus, or to a His–FLAG tag at the C-terminus. The presence of these tags significantly reduced the Stb6-mediated cell death response compared with the untagged AvrStb6 protein, suggesting that tagging this small protein may interfere with recognition by Stb6 (Fig. 3a,b).

**Figure 3:**
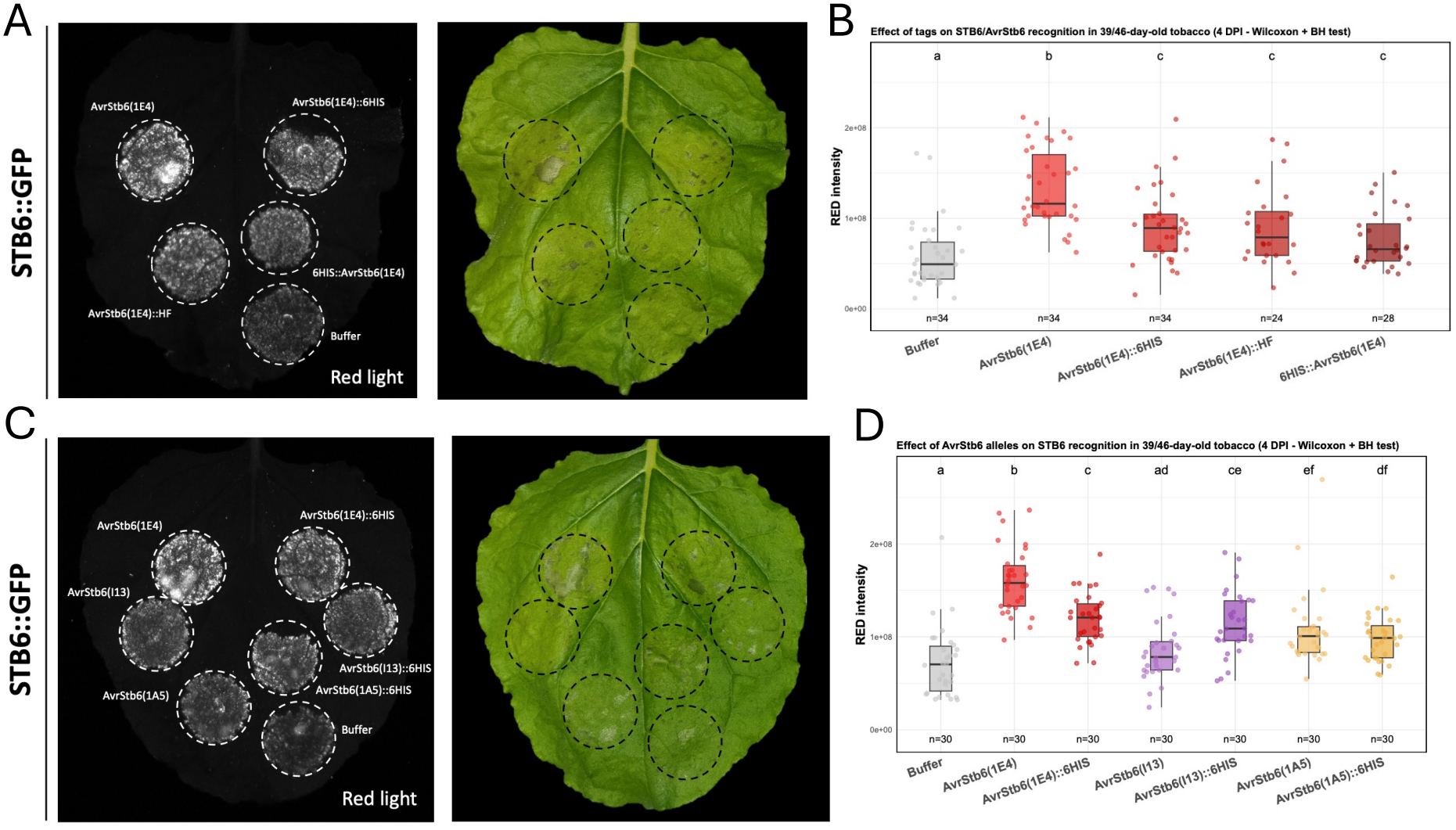
The presence of tags significantly impacts AvrStb6 recognition by Stb6 in *N. benthamiana* and the intensity of Stb6 induced cell death is dependent on the AvrStb6 haplotype. (A) A representative *N. benthamiana* leaf with infiltration sites expressing Stb6:GFP with AvrStb6(1E4) with C- and N-terminal tags and (B) a boxplot depicting cell-death induced by each tagged version of AvrStb6(1E4), quantified by measuring background-corrected red fluorescence in leaves four days after agro-infiltration. The dots indicate individual measurements from independent infiltration sites (n = 24–34). **Increases in “RED intensity” signify increased cell-death**. Significant differences between the combinations were assessed using the Wilcoxon test (BH correction). (C) A representative *N. benthamiana* leaf with infiltration sites expressing Stb6:GFP with three different isoforms of AvrStb6 and (D) a boxplot depicting cell-death induced by each isoform, quantified by measuring background-corrected red fluorescence in leaves four days after agro-infiltration. The dots indicate individual measurements from independent infiltration sites (n = 20-30). **Increases in “RED intensity” signify increased cell-death**. Significant differences between the combinations were assessed using the Wilcoxon test (BH correction).

We investigated whether this assay would be suitable to evaluate the level of *Stb6* triggered response by different isoforms of AvrStb6. While AvrStb6 isoform 1 from isolate 1E4 triggers a strong resistance response by Stb6, Stephens et al. (2021) previously showed that an isolate carrying isoform 13 of AvrStb6 triggered a quantitative resistance response of Cadenza carrying *Stb6* (Stephens et al. 2021a). This isoform was then expressed in *N. benthamina* without or with an His tag in its C-terminal end and with the presence of the resistant or susceptible alleles of Stb6. The tagged version of AvrStb6 isoform I13 trigger a cell death phenotype with an intermediate intensity compared to the avirulent and virulent AvrStb6 alleles. We currently do not have a hypothesis to explain this phenomenon, and perhaps further screening into AvrStb6 structure, and residues important for recognition, will shed light on this observation (Fig. 3c,d).

### Stb6 auto-activity and AvrStb6 activated Stb6 immune responses are eliminated in an Stb6 kinase mutant (I447N)

An Stb6 allele from the wheat cultivar, Courtot, does not display AvrStb6-triggered immunity, and *Z. tritici* isolates expressing avirulent alleles of AvrStb6 are virulent on this cultivar (Saintenac et al. 2018). This Stb6 allele has a kinase mutation (I447N). We aimed to use this kinase mutant Stb6 variant to assess whether the Stb6 signalling (both auto-activity and AvrStb6-activated immune signalling), were directly due to Stb6’s kinase activity, and not due to a yet unidentified signalling partner. To assess auto-activity of Stb6(I447N), individual spots of Stb6:GFP, AvrStb6 (no tag), Stb6(I447N):GFP, and -:GFP were transiently expressed via agroinfiltration (OD600 0.6). Cell-death was visualised using an Amersham Typhoon using the Cy5 emission filter (625nm) (Fig. 4a) and, subsequently, GFP fluorescence was visualised using the Cy2 emission filter (525nm) (Fig. 4b). Spots expressing Stb6 resulted in a low level of auto-active cell-death. No cell-death was observed in spots expressing AvrStb6 (no tag), Stb6(I447N):GFP, Cf-4:GFP (Fig. 4a). We subsequently examined GFP fluorescence for spots expressing AvrStb6 (no tag); Stb6(I447N):GFP; and Cf-4:GFP. No fluorescence was observed in spots expressing AvrStb6 (no tag); however, both Stb6(I447N):GFP and Cf-4:GFP-expressing spots fluoresced, indicating the expression of GFP (Fig. 4b).

**Figure 4:**
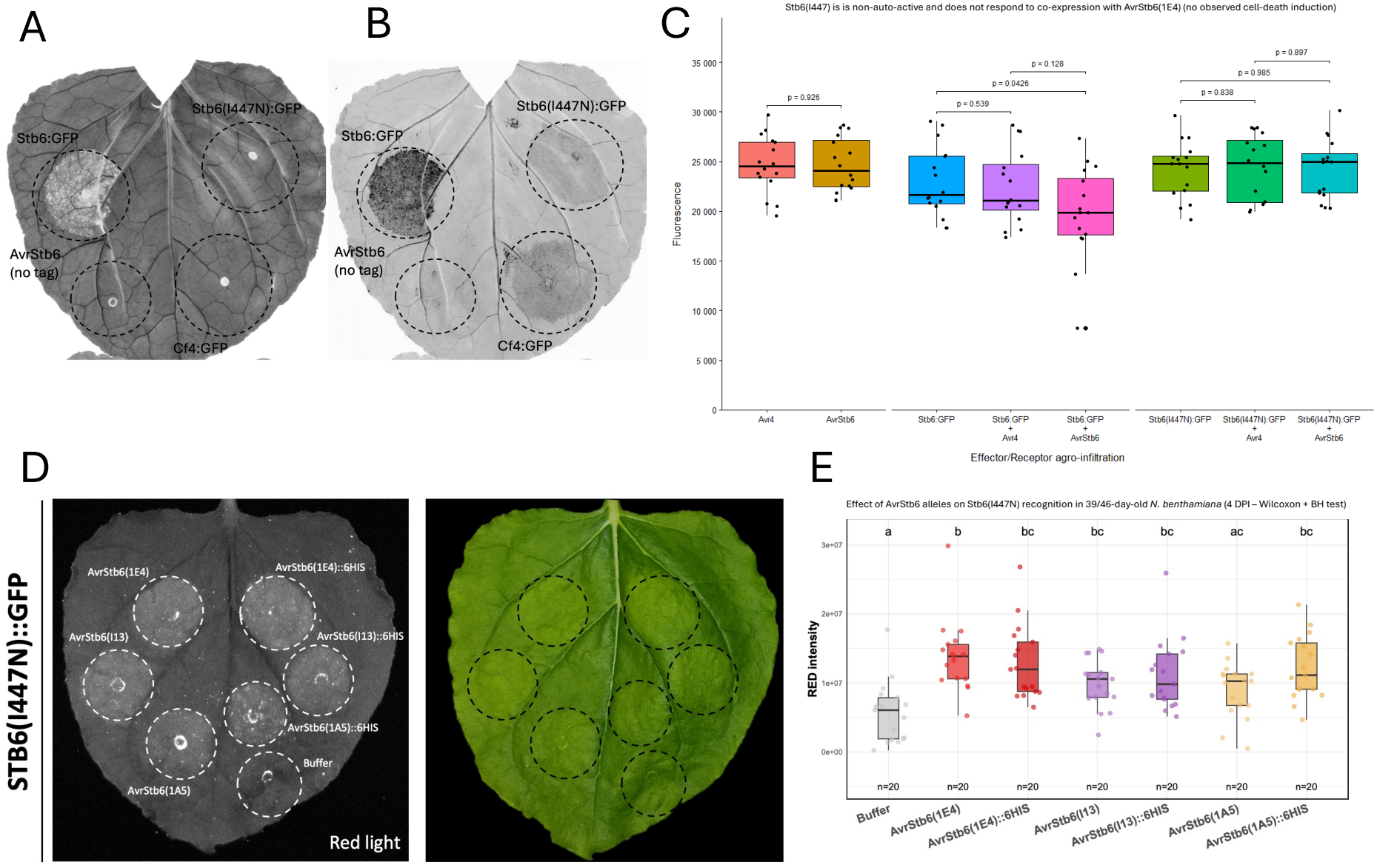
the Stb6 kinase mutant I447 inhibits Stb6 auto-activity and AvrStb6-triggered cell-death. (A) A representative leaf expressing Stb6:GFP, AvrStb6 (no tag), Cf-4:GFP, and Stb6(I447N):GFP scanned using a 625nm emission filter, to image cell-death fluorescence. B. A representative leaf expressing Stb6:GFP, AvrStb6 (no tag), Cf-4:GFP, and Stb6(I447N):GFP scanned using a 525nm emission filter, to image cell-death fluorescence and GFP. C. A boxplot displaying redlight fluorescence measurements of receptor/effector treatments agroinfiltrated into *N. benthamiana* leaves (n = 16). **A decrease in “Fluorescence” signifies a decrease in redlight fluorescence and, therefore, an increase in cell-death.** Stb6(I447N) treatments resulted in no significant levels of cell-death activation. (D) a redlight and RGB representative leaf where infiltration sites were expressing Stb6(I447N):GFP and different isoforms of AvrStb6. (E) A boxplot depicting cell-death induced by each AvrStb6 isoform expressed with Stb6(I447N):GFP quantified by measuring background-corrected red fluorescence in leaves four days after agro-infiltration. The dots indicate individual measurements from independent infiltration sites (n = 20). **Increases in “RED intensity” signify increased cell-death**. Significant differences between the combinations were assessed using the Wilcoxon test (BH correction).

To confirm that the observed GFP fluorescence is an accurate proxy measurement of Stb6(I447N):GFP expression for subsequent assays, protein was extracted from four leaves (extracted from four infiltration spots of each of AvrStb6 (no tag), Stb6(I447N):GFP, and Cf-4:GFP), which were used to perform a western blot analysis visualisation, using mouse αGFP antibodies (and HRP-conjugated, goat, αMouse secondary antibodies conjugated with an alkaline phosphatase for colorimetric visualisation). We used both initial extraction product (input), and protein extraction product which we concentrated using antiGFP resin (Chromatek). We only observed expression of Cf-4 and Stb6(I447N) in the concentrated samples (not input) (Supp. Fig. 2). Both samples migrated higher than predicted on the western blot; however, the results were consistent with previously recorded observations for both Cf-4 (Liebrand et al. 2012) and Stb6 (Stephens 2022).

Next, we assessed whether AvrStb6 immune signalling was also eliminated for the Stb6(I447N) mutant. We agroinfiltrated independent spots to express Arv4 + Stb6:GFP, AvrStb6(1E4) + Stb6:GFP, Avr4 + Stb6(I447N), and AvrStb6(1E4) + Stb6 (I447N). Stronger cell-death developed in spots co-expressing Stb6 + AvrStb6(1E4); however, no cell-death developed in either of the Stb6(I447N):GFP-expressing spots (Fig. 4c). We visualised GFP fluorescence in both the Avr4 + Stb6(I447N):GFP-expressing spots and AvrStb6 + Stb6(I447N):GFP spots, which indicates Stb6(I447N):GFP, despite no cell-death (All raw images (Cy5 and Cy2) are included in the Supplementary Files). Further, we expressed AvrStb6(1E4) and the additional two virulent alleles of AvrStb6 (I13 and 1A5) along with Stb6(I447N):GFP. As expected, none of the AvrStb6 alleles triggered an immune response when co-expressed with Stb6(1447N):GFP (Fig. 4D,F).

### AvrStb6-induced cell-death when transiently expressed in *N. benthamiana* is BAK1- and Sobir1-independent

Various receptor-like kinases (RLKs) and receptor-like proteins (RLPs) (such as Cf-4), signal through the conserved RLK co-receptors, BAK1 and/or Sobir1. WAKs are presumed to be BAK1-independent and autoactive Stb6 expressed alone was observed to be BAK1-independent (Stephens 2022). We aimed to confirm these previous observations via co-expression of AvrStb6 and Stb6 in *N. benthamiana* plants for which expression of either BAK1 or Sobir1 was suppressed via virally-induced gene silencing (VIGS). As a negative control, *N. benthamiana* plants were also agroinfiltrated with plasmids for VIGS silencing of GFP. For silencing controls, we again used Avr4 co-expressed with CF-4 which are BAK1/Sobir1-dependent. We also included an additional negative control effector replacement, and HF tag expressed with an N-terminal signal peptide (sHF).

Cf-4, Stb6, sHF, Avr4, and AvrStb6(1E4) were each expressed on one side of *N. benthamiana* leaves silenced for either GFP, Sobir1, or BAK1 (Supp. Fig 3a,b,c). On the other side of the leaves sHF, Avr4, and AvrStb6(1E4) were co-agroinfiltrated with either Cf-4 or Stb6. Avr4/Cf-4 induced cell-death in GFP silenced plants, but not BAK1 or Sobir1. In the same leaves, AvrStb6(1E4)/Stb6 all induced cell-death (beyond the background auto-active cell-death in each of the other Stb6-positive agroinfiltration sites). Both the AvrStb6-induced cell-death and low-level auto-activity in each of the Stb6 agroinfiltrated sites in this assay indicate the Stb6-signalling is BAK1- and Sobir1-independent, confirming the previously described results (but with the addition of AvrStb6-triggered response). As these results were performed in VIGS plants and only used the elimination of Avr4/Cf-4 cell-death as the metric for successful Sobir1/BAK1 silencing, future studies into Stb6 signalling and its partner requirements should repeat these assays, perhaps using stable knock-out mutant lines.

## Discussion

*Zymoseptoria tritici* is a major fungal pathogen of wheat, and is responsible for the disease, septoria tritici blotch (STB) (Fones and Gurr 2015; Torriani et al. 2015). Populations of this pathogen show a high extent of genetic variation among individuals; notably the allelic composition of effectors has extensive variability (Tobian Herreno et al. 2025; McDonald et al. 2022; Stephens et al. 2021a; Brunner and McDonald 2018). It is considered that this exceptional genetic variation allows *Z. tritici* to rapidly overcome resistances in wheat. Accordingly, it is very important to study the interactions between wheat immune receptors and *Z. tritici* effectors, resistance signalling occurs, and how resistance breaks down. The focus receptor of this study, the wheat WAK, Stb6, was the first cloned *Stb* resistance gene (Saintenac et al. 2018). Stb6’s cognate effector, AvrStb6 (Zhong et al. 2017) is highly expressed by *Z. tritici* at its hyphal tips and it is hypothesised that recognition occurs shortly after fungal penetration through the host’s stomata (Alassimone et al. 2024). Currently the molecular Stb6-AvrStb6 interactions remain unclear, which makes our developments in this study important for future work researching this system. Herein, we demonstrate that Stb6 can be co-expressed with AvrStb6 in the model plant, *Nicotiana benthamiana,* and that, together, they a clear cell-death response. This heterologous system for screening Stb6-AvrStb6 interactions provides a framework to develop new projects to study this effector/receptor pair in greater detail, and perhaps, WAK immune signalling more broadly.

Wall-associated-kinases (WAKs and WAKLs) are important receptors in plant pathogen interactions. A related example is the interaction between a wheat WAK, Snn1 and its cognate effector, SnTox1 from the necrotrophic pathogen, *Parastagonospora nodorum* (Shi et al. 2016). In wheat, this interaction leads to a strong cell-death response, and subsequent susceptibility to the pathogen. Intriguingly, AvrStb6/Stb6 interactions in wheat are not reported to result in cell-death, which is at odds to the *N. benthamiana* heterologous system. One speculative hypothesis might be that a threshold of defence activation is not achieved during the stomatal penetration of *Z. tritici*. It has been demonstrated that a “mutual potentiation” between cell-surface pattern-recognition receptors and intracellular nucleotide-binding leucine-rich repeat (NLR) receptors is required to generate an immune-related cell-death response (Ngou et al. 2021). Perhaps due to the early recognition of AvrStb6, there is insufficient “mutual potentiation” of additional pathogen associated molecular pattern (PAMP) receptors with the low-level of fungal biomass; however, this is just speculation and would need testing. Alternatively, we are simply studying this system independent of other co-interacting wheat proteins and/or *Z. tritici* effectors that could regulate/suppress the cell-death phenotype. For example, we currently do not know if Stb6-induced cell-death is NLR dependent, but it is quite possible that yet unidentified NLRs are responsible for this phenotype.

Downstream NLRs are known to assist in mediation of cell-death induced by cell-surface receptors. For example, the tomato RLP, Cf-4, which we used in this study as a positive control, signals through specific NLRs (Kourelis et al. 2022). These NLRs are the hub NRLs, NRC2/3, from the solanaceous NRC network (Wu et al. 2017). In the NRC network, multiple related NLRs act as sensors, and use the different NRC NLRs as co-signalling partners (Wu et al. 2017). It is currently unknown whether Cf-4 (co-signalling with the RLKs, Sobir1 and BAK1) directly signals through the NRC NLRs directly, or indirectly, via a specific NRC-dependent NLR (Kourelis et al. 2022). However, since the NRC NLRs are Solanaceous-specific receptors, it is less likely they are Stb6’s downstream receptor. We recently showed that there is a specific RPP13-like NLR-encoding gene that is significantly up-regulated in expression during avirulent *Zymoseptoria-*grass-host interactions and, In contrast, the expression of the same NLR gene is suppressed during compatible interactions (Hansen et al. 2025). Further, another WAKL, WAKL20, was found to negatively regulate RPP13-like NLRs by inhibiting activation (Zhong et al. 2025). With the ability to screen Stb6/AvrStb6 in a heterologous system, we are now able to begin assessing whether such co-signalling candidates functionally play a role in the immune signalling of Stb6, and other WAKs.

The challenge in developing this screen was to disentangle the basal level of auto-active cell-death induced by Stb6 when expressed alone in *N. benthamiana* from the AvrStb6-activated Stb6 immune response, which has previously been discussed as an issue (Stephens 2022). By successfully achieving this, our results indicate that Stb6 has two levels of immune signalling: low level, basal, AvrStb6-independent immune signalling, and stronger effector-triggered activation. Auto-active immune receptors can be deployed to enhance broad-range pathogen resistance. Accordingly, it would be worth exploring whether this AvrStb6-independent Stb6-immune signalling is present in wheat and if it provides any basal levels of immune signalling. In addition to assessing Stb6’s potential as a broad-range resistance receptor, with the ability to screen AvrStb6 and Stb6 in *N. benthamiana* we can also potentially address the possibility of engineering Stb6 to alter recognition specificity. Exciting work has been performed recently in the field of immune receptor engineering to expand recognition specificity at the effector/receptor interface, or to add entirely new domains with new recognition capabilities (De la Concepcion et al. 2019; Kourelis et al. 2023; Seong et al. 2025; Xi et al. 2026). Although we are not yet in the position to precision engineer expanded recognition specificity of Stb6, having a screening system opens the possibility in the future for such work to be considered.

In the shorter term, before considering receptor-engineering, we can begin by using the *N. benthamiana* system to screen the activity of natural Stb6 allelic variant activity from wheat. Similarly, we can screen AvrStb6-insensitive Stb6 mutants. If we can begin to understand which amino acid residues and protein domains are important for AvrStb6 recognition, we can consider exploring the possibility of targeted mutations aimed at resurrecting resistance against AvrStb6 virulent alleles. Any efforts towards enhancing disease resistance and better understanding immunity against important pathogens, such as *Z. tritici,* is essential. Accordingly, the approach presented here can help guide our future studies dissecting STB resistance receptor signalling.

## Supporting information

Supplementary_files_and_raw_images

## Acknowledgements

The authors thank Mark Youles for providing the plasmids pICSL22011 (HF-tag) and pICSL22012 (GFP-tag). We thank Andrea Sanchez-Vallet, Simon Williams and Peter Solomon for helpful discussions. We thank Jack Rhodes for providing Sobir1 and BAK1 VIGS constructs and Isabel Saur for kindly providing GFP VIGS constructs. We thank Marco Guerreiro for assisting with Fig. 2c and Fig. 4c plot generation. We thank Christopher Stephens for correspondence about Stb6 western blot analysis. E. Thynne was funded by a Marie Skłodowska-Curie Early-Stage grant from the European Research Commission and is currently employed on an Oxford University Senior Research Fellowship (with affiliation to the Oxford Global Health Initiative). The research was further supported by the European Research Council under the European Union’s Horizon 2020 research and innovation program by a consolidator grant FungalSecrets, ID 101087809 to E. Stukenbrock. This research was also supported by the ANR project ANR-22-CE43-0013.

## Supplementary Materials

**Supplementary Figure 1:**
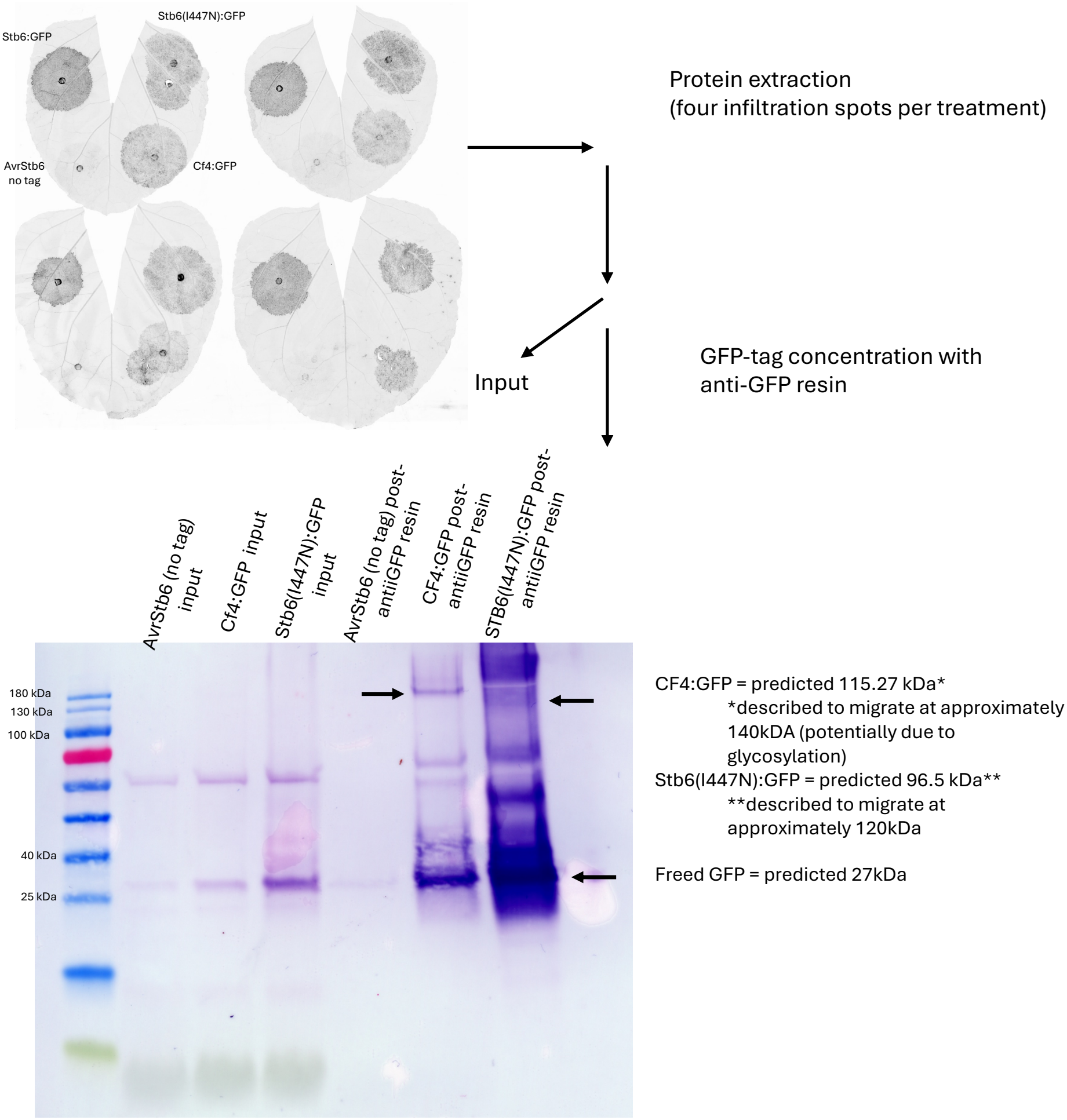
Expression of Stb6:HF in *N. benthamiana* results in an auto-active cell-death signalling phenotype. (A) Representative infiltration spots from a four-week-old leaf demonstrating auto-active cell-death when Stb6:HF is expressed. (B) Representative infiltration spots from a six-week-old leaf demonstrating auto-active cell-death when Stb6:HF is expressed. Auto-active cell-death is decreased in older, mature leaves. C. Cell-death development across 11, five-to-eight-week-old leaves, demonstrating an increase in cell-death correlating with the increase in *Agrobacterium* OD600 values agroinfiltrated.

**Supplementary Figure 2:**
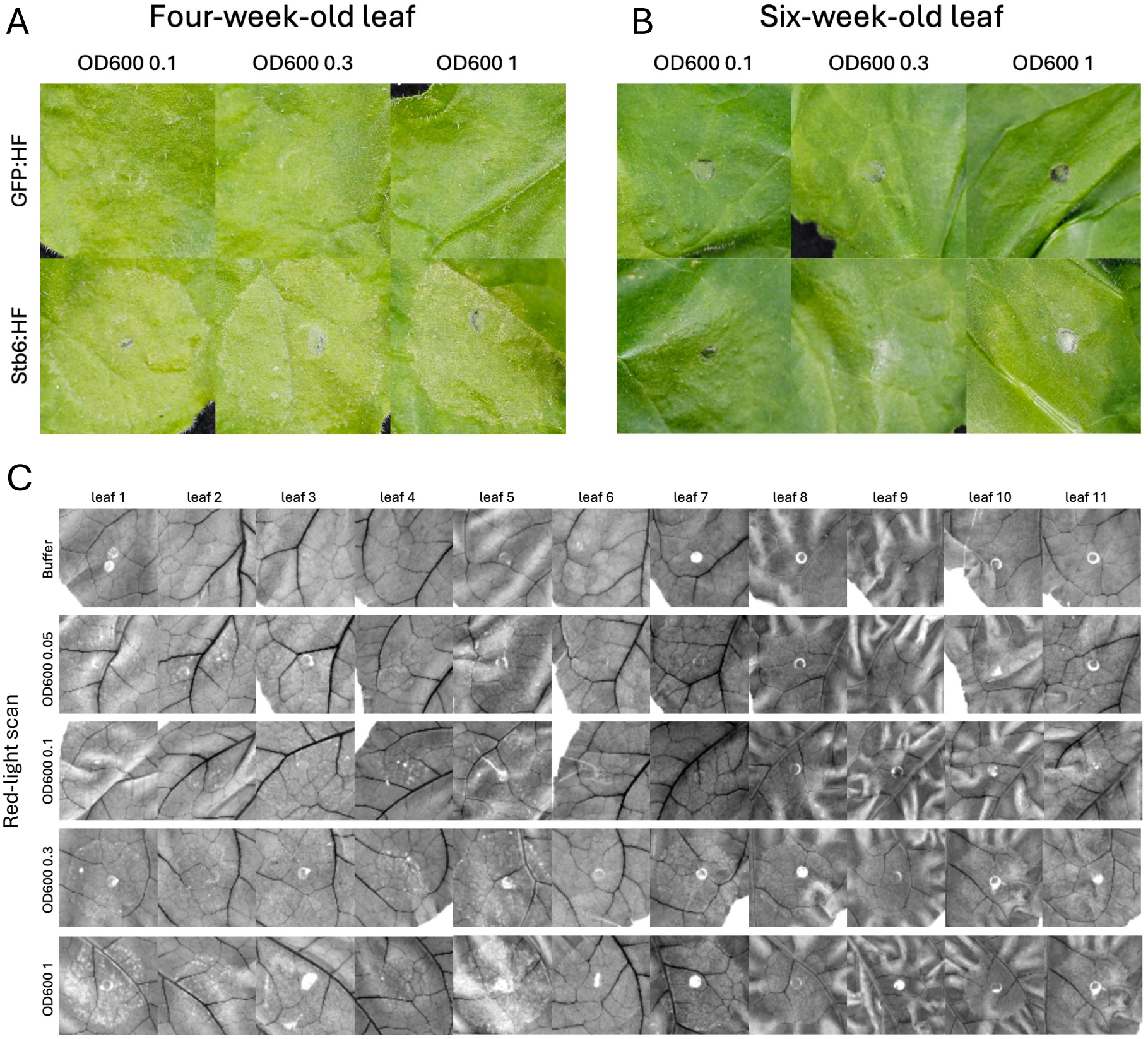
Protein extraction workflow and western blot visualisation (colorimetric) of Cf-4:GFP and Stb6(I447N):GFP. Protein was extracted from four infiltration spots of each of AvrStb6 (no tag), Cf-4:GFP, and Stb6(I447N):GFP. Further, to concentrate the GFP-tagged protein, antiGFP resin was used. Both Cf-4:GFP (predicted = 115.27kDa) and Stb6(I447N):GFP (predicted = 96.5 kDa) (without signal peptides) migrated higher on the gel than expected; however, similar migration patterns have been described for both Cf-4 and Stb6.

**Supplementary Figure 3:**
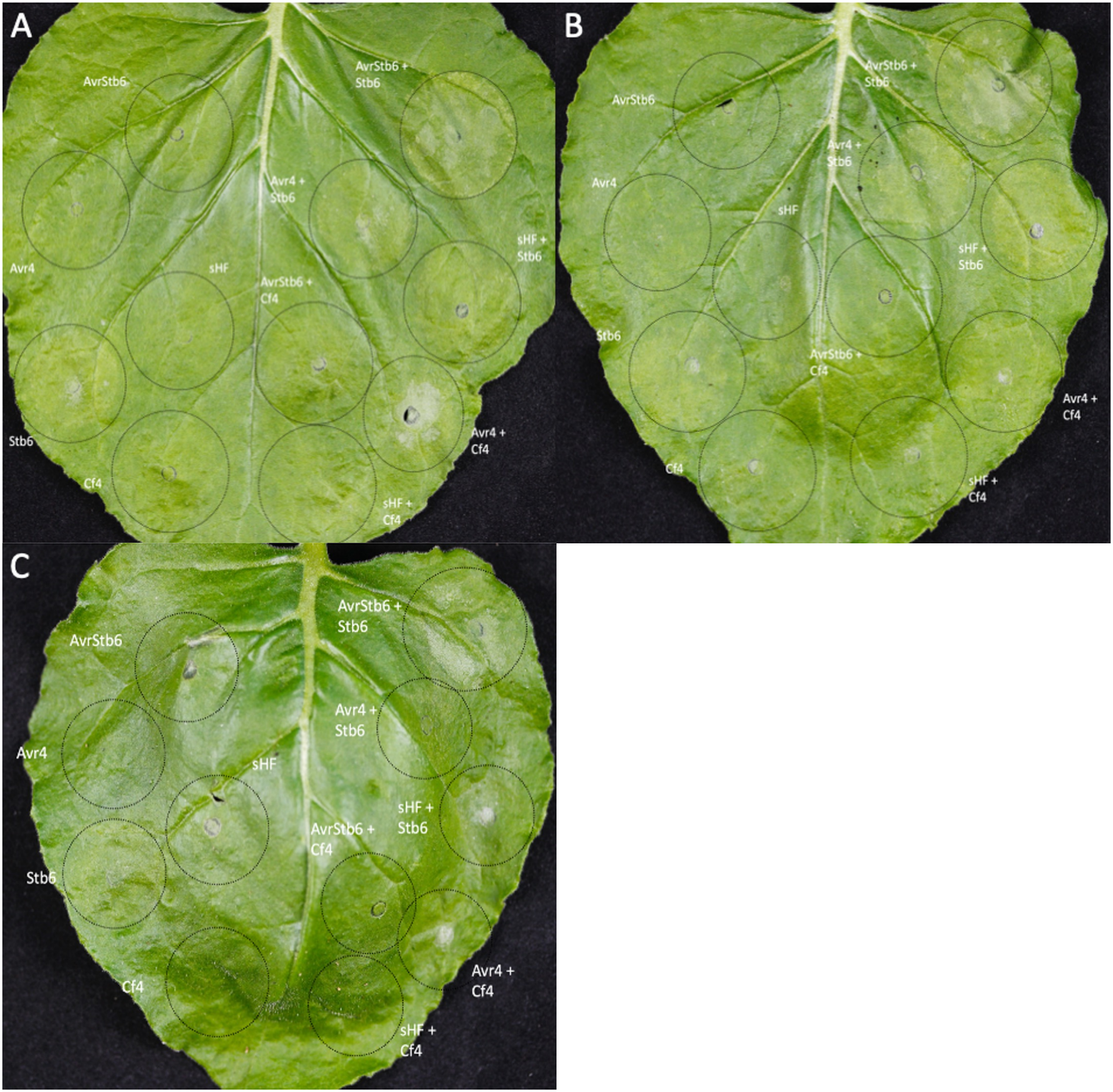
The Stb6-immune signalling response is BAK1/Sobir1-independent. **A.** GFP-VIGS leaf, infiltrated with combinations of secreted HF tag (sHF) (negative control) and effectors Avr4 and AvrStb6(1E4), with receptors Cf-4 and Stb6. OD600 of 0.3 used for each independent agrobacterium treatment. **B.** Sobir1-VIGS leaf, infiltrated with combinations of secreted HF tag (sHF) and effectors Avr4 and AvrStb6, with receptors Cf-4 and Stb6. OD600 of 0.3 used for each independent agrobacterium treatment. **C.** BAK1-VIGS leaf, infiltrated with combinations of secreted HF tag (sHF) and effectors Avr4 and AvrStb6, with receptors Cf-4 and Stb6. OD600 of 0.3 used for each independent agrobacterium treatment.

