## Supplementary figures and images for "Heterologous expression of the wheat wall-associated kinase-like protein, Stb6, in *Nicotiana benthamiana* allows analysis of immune activation"

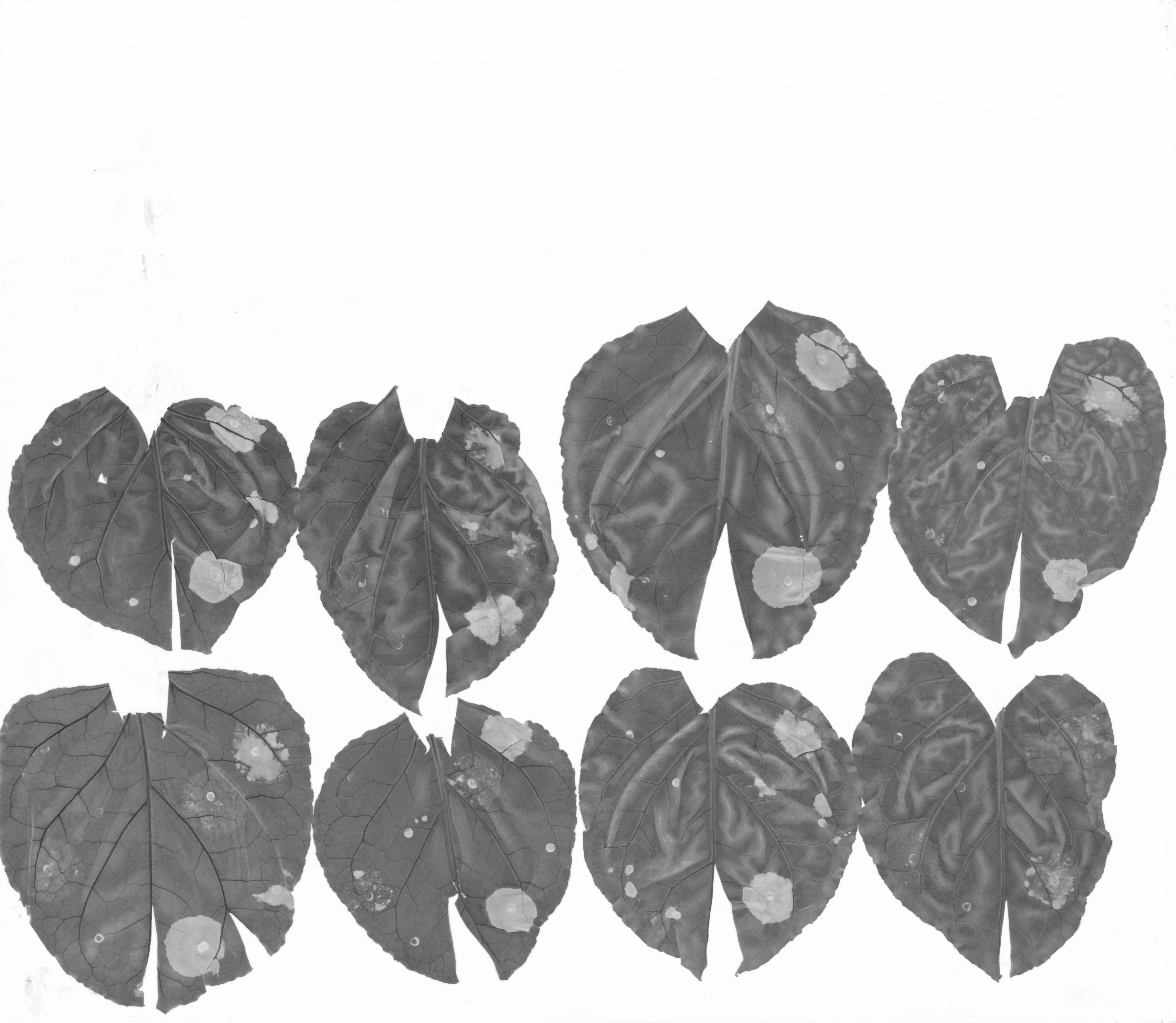

Supplement: Supplementary_files_and_raw_images [file 772428_file02.zip › Supplementary_files/Figure_2_raw_images_and_data_files/20260608-144144-[Cy5].tif]

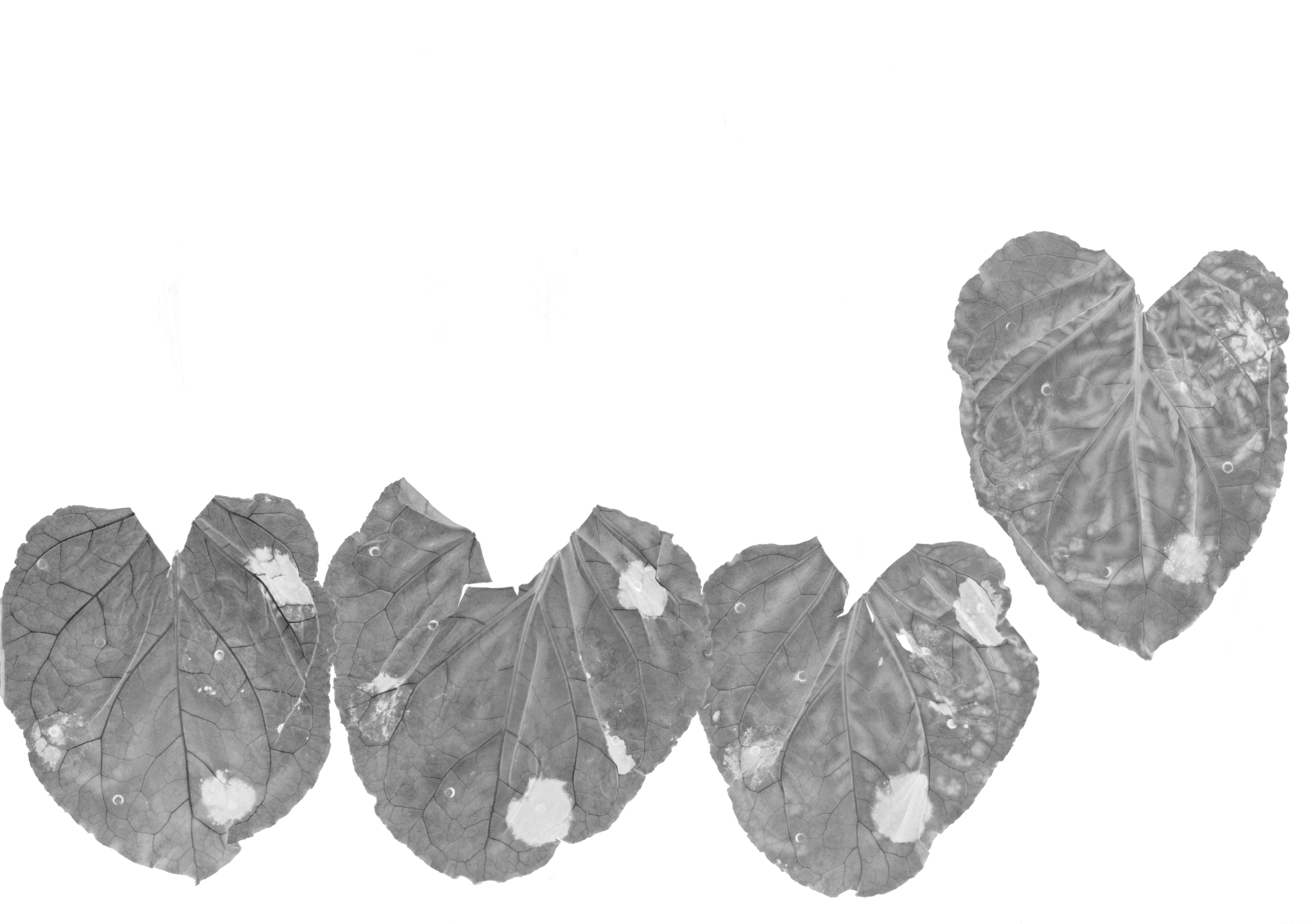

Supplement: Supplementary_files_and_raw_images [file 772428_file02.zip › Supplementary_files/Figure_2_raw_images_and_data_files/20260907-150734_stb6-[Cy5].tif]

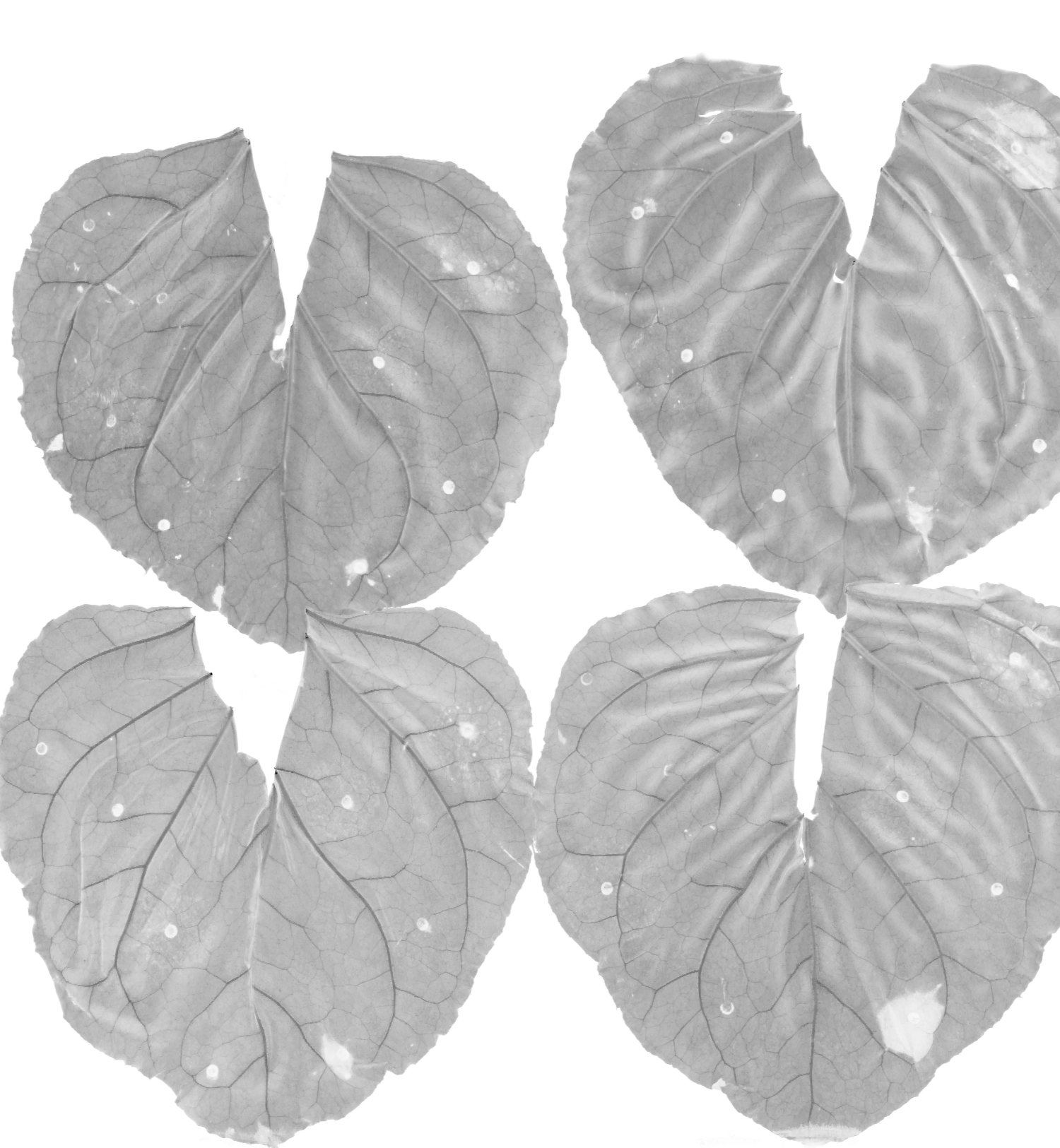

Supplement: Supplementary_files_and_raw_images [file 772428_file02.zip › Supplementary_files/Figure_2_raw_images_and_data_files/20261027-182919_stb6_avr-[Cy5].tif]

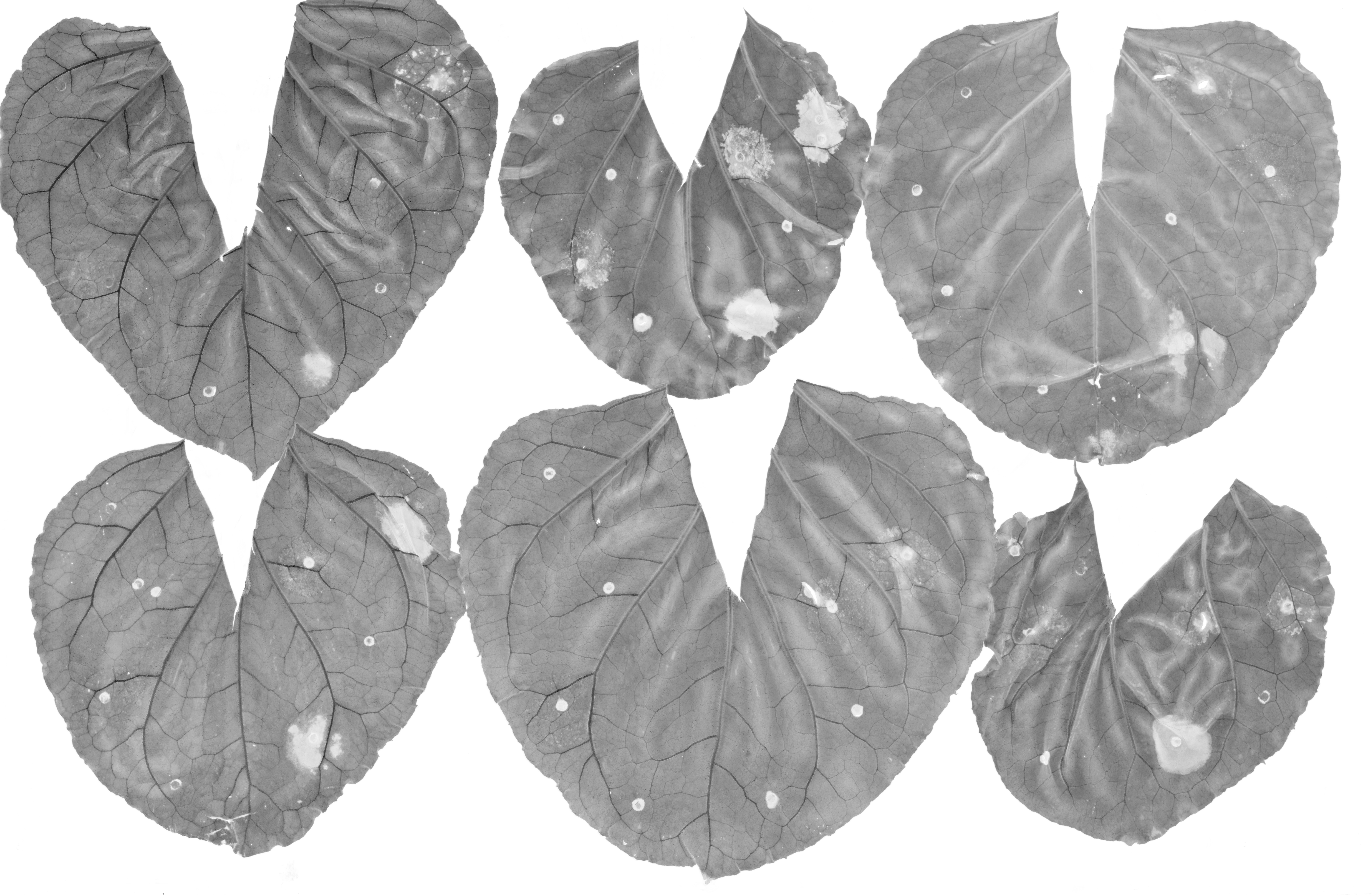

Supplement: Supplementary_files_and_raw_images [file 772428_file02.zip › Supplementary_files/Figure_2_raw_images_and_data_files/20261030-170240_stb6avr-[Cy5].tif]

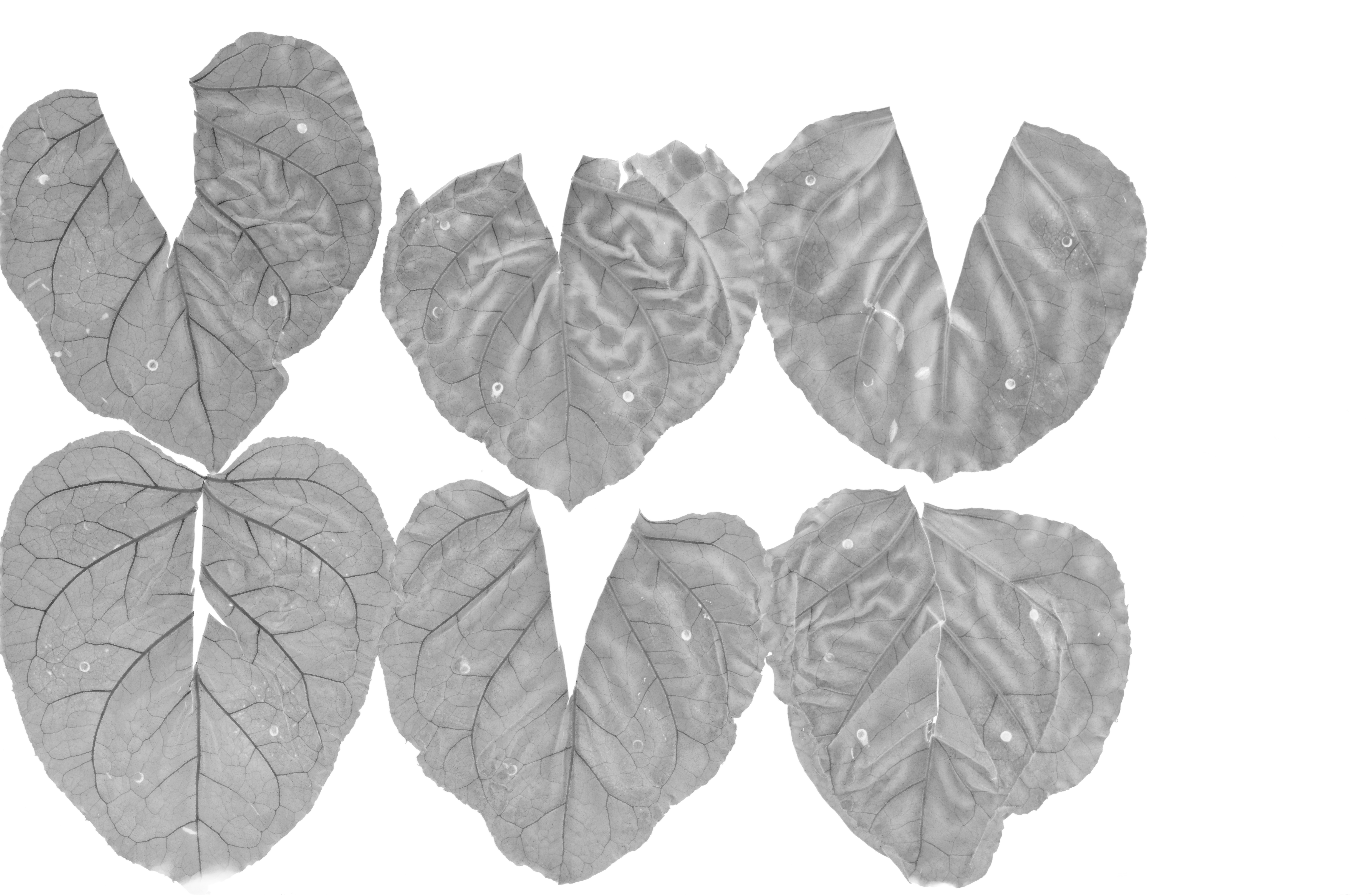

Supplement: Supplementary_files_and_raw_images [file 772428_file02.zip › Supplementary_files/Figure_S1_raw_images/Stb6_concentration_3-[Cy5].tif]

### Slide 1
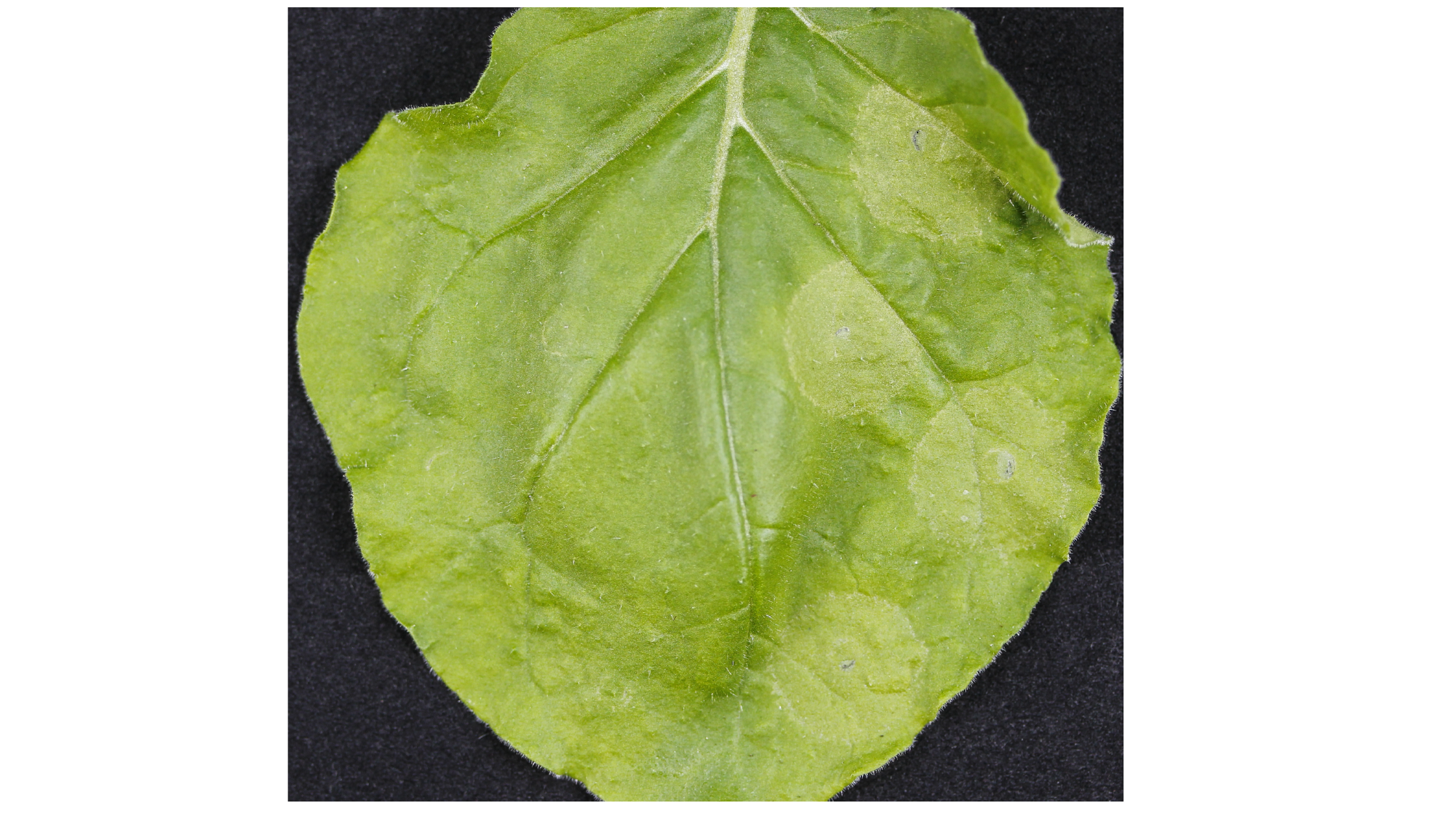

### Slide 2
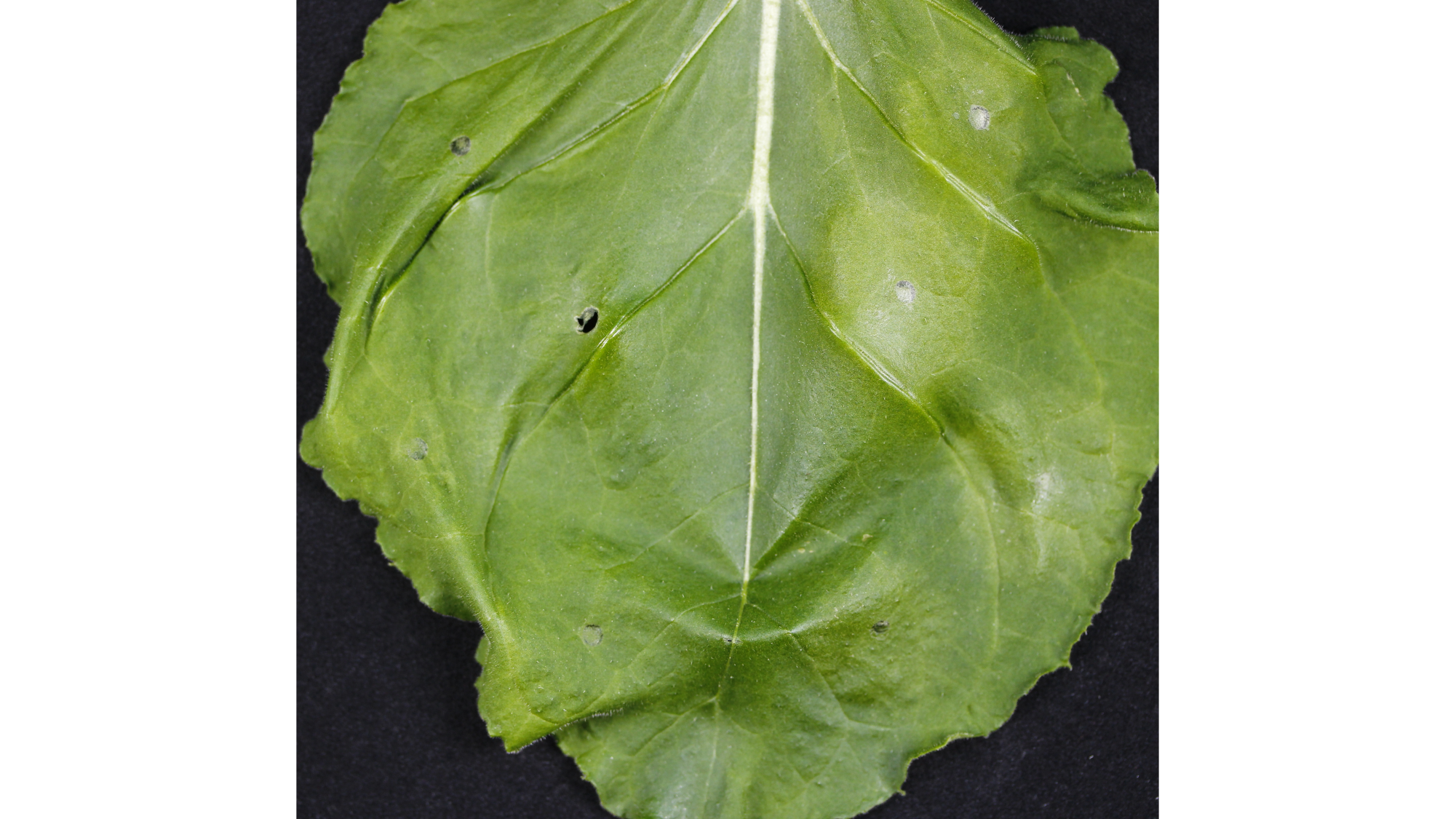

Supplement: Supplementary_files_and_raw_images [file 772428_file02.zip › Supplementary_files/Figure_S1_raw_images/Figure_S1_A_B.pptx]

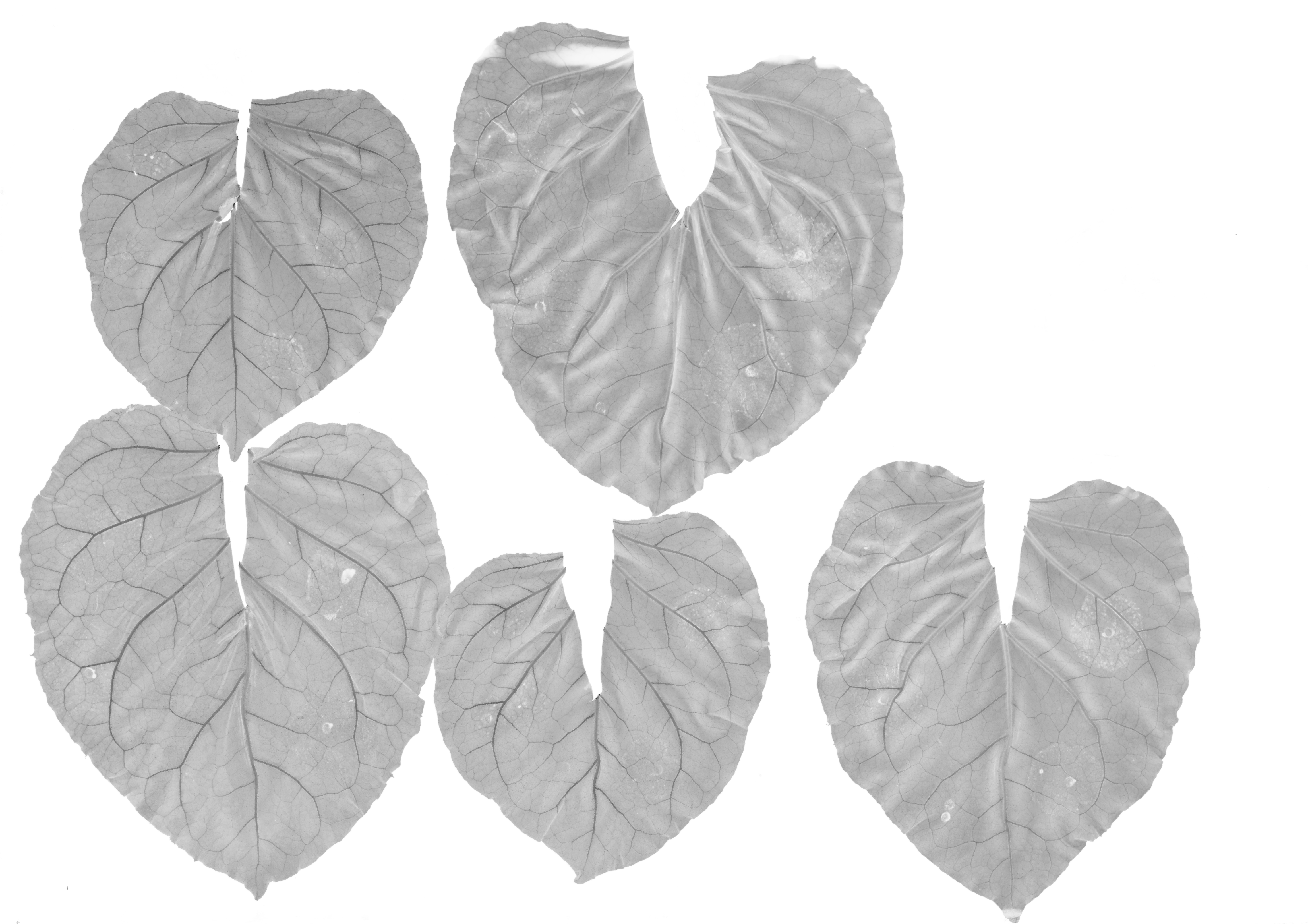

Supplement: Supplementary_files_and_raw_images [file 772428_file02.zip › Supplementary_files/Figure_S1_raw_images/Stb6_concentration_1-[Cy5].tif]

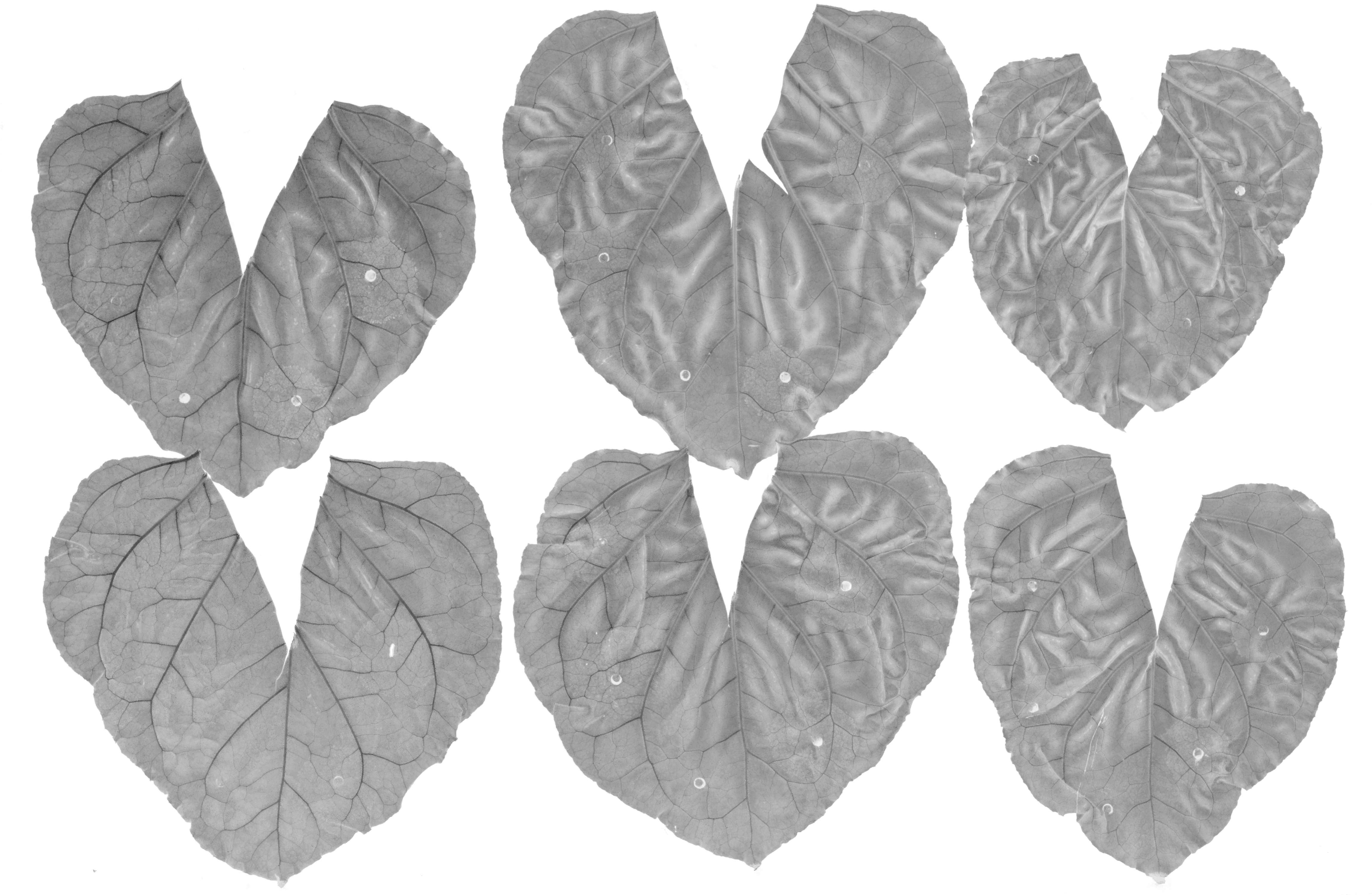

Supplement: Supplementary_files_and_raw_images [file 772428_file02.zip › Supplementary_files/Figure_S1_raw_images/Stb6_concetration_2-[Cy5].tif]

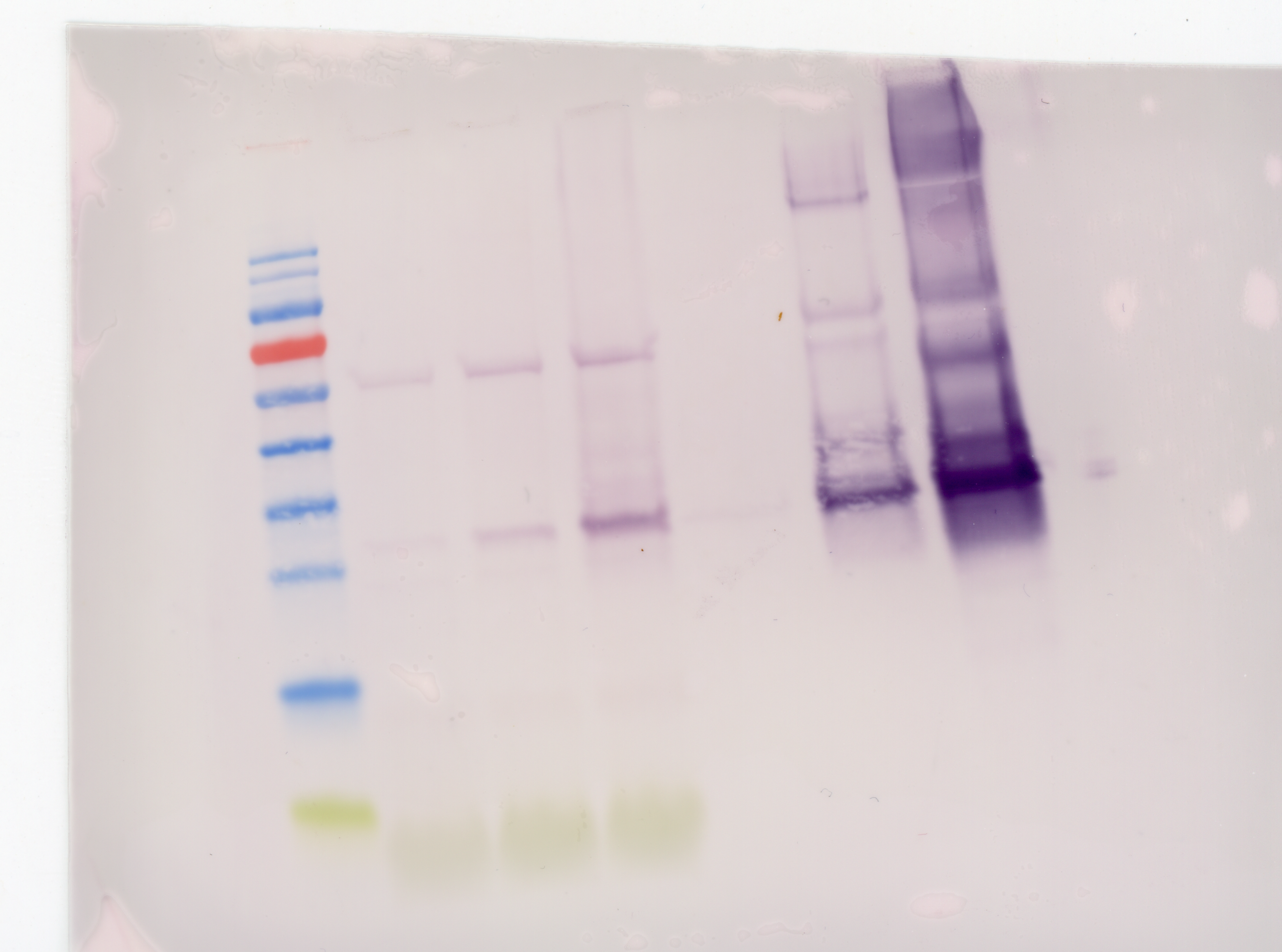

Supplement: Supplementary_files_and_raw_images [file 772428_file02.zip › Supplementary_files/Figure_S2_raw_blot/Stb6(I447N)_blot_scan_1.tif]

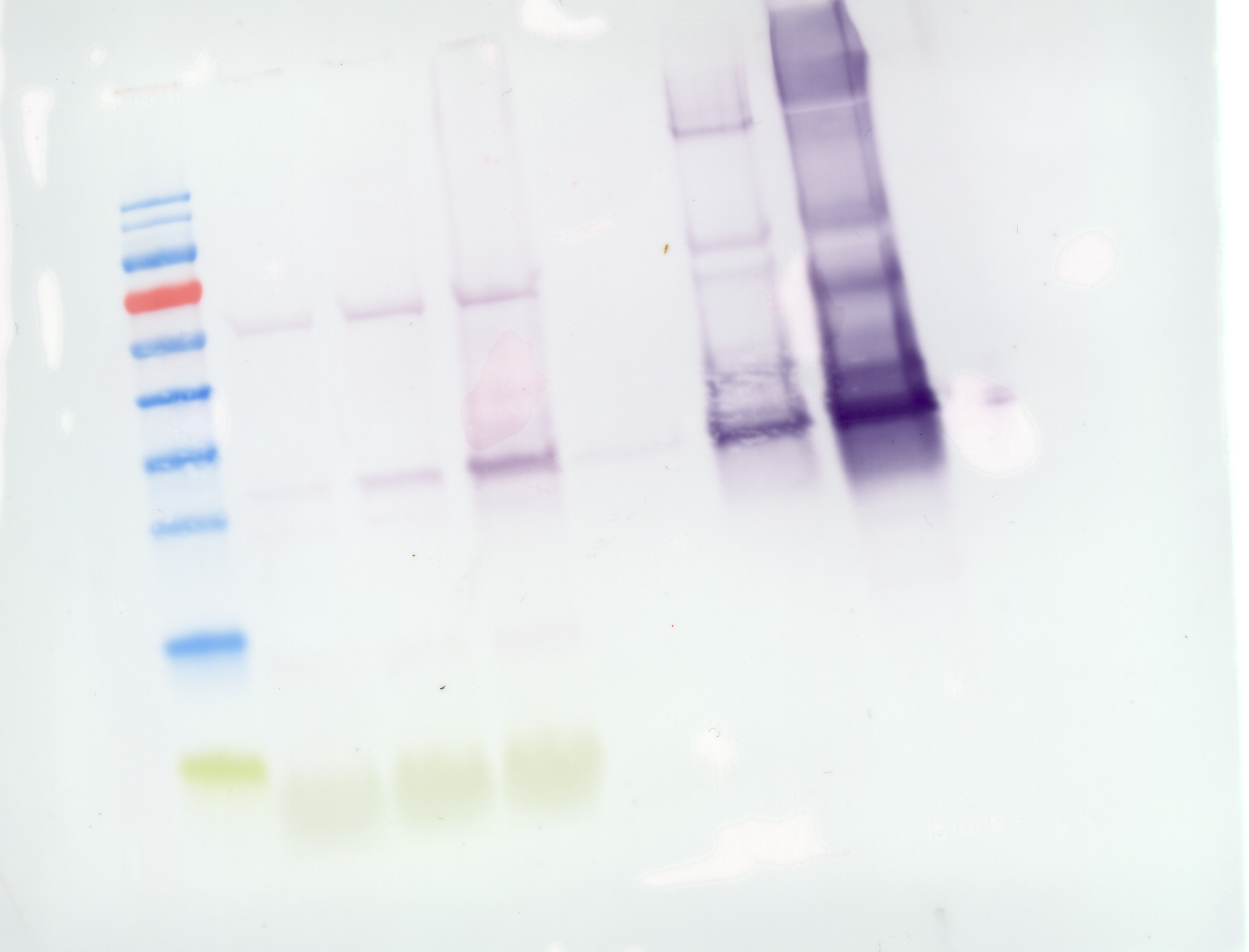

Supplement: Supplementary_files_and_raw_images [file 772428_file02.zip › Supplementary_files/Figure_S2_raw_blot/Stb6(I447N)_blot_scan_2.tif]

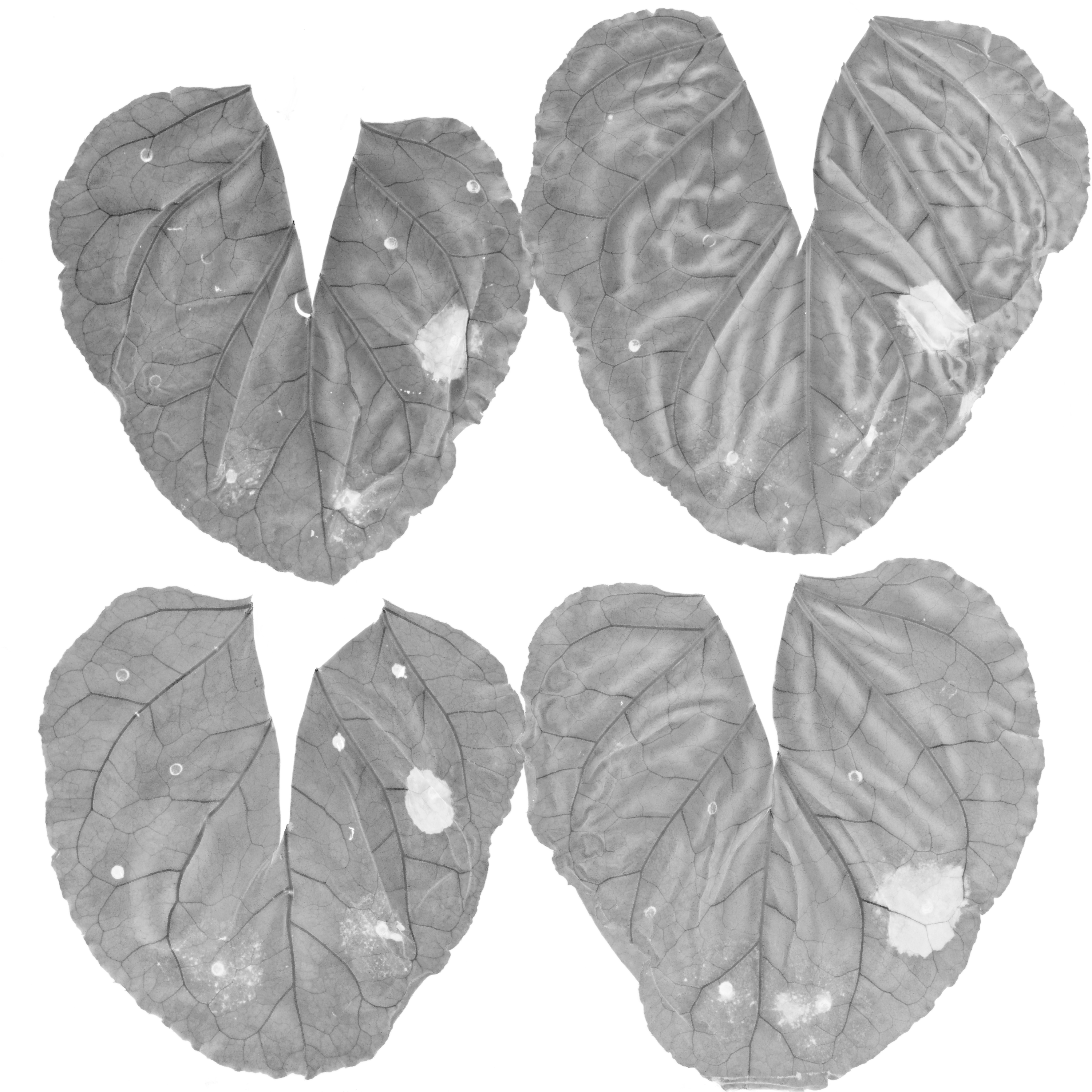

Supplement: Supplementary_files_and_raw_images [file 772428_file02.zip › Supplementary_files/Figure_4/Panel_C/Stb6I447N_and_avrs_1-[Cy5].tif]

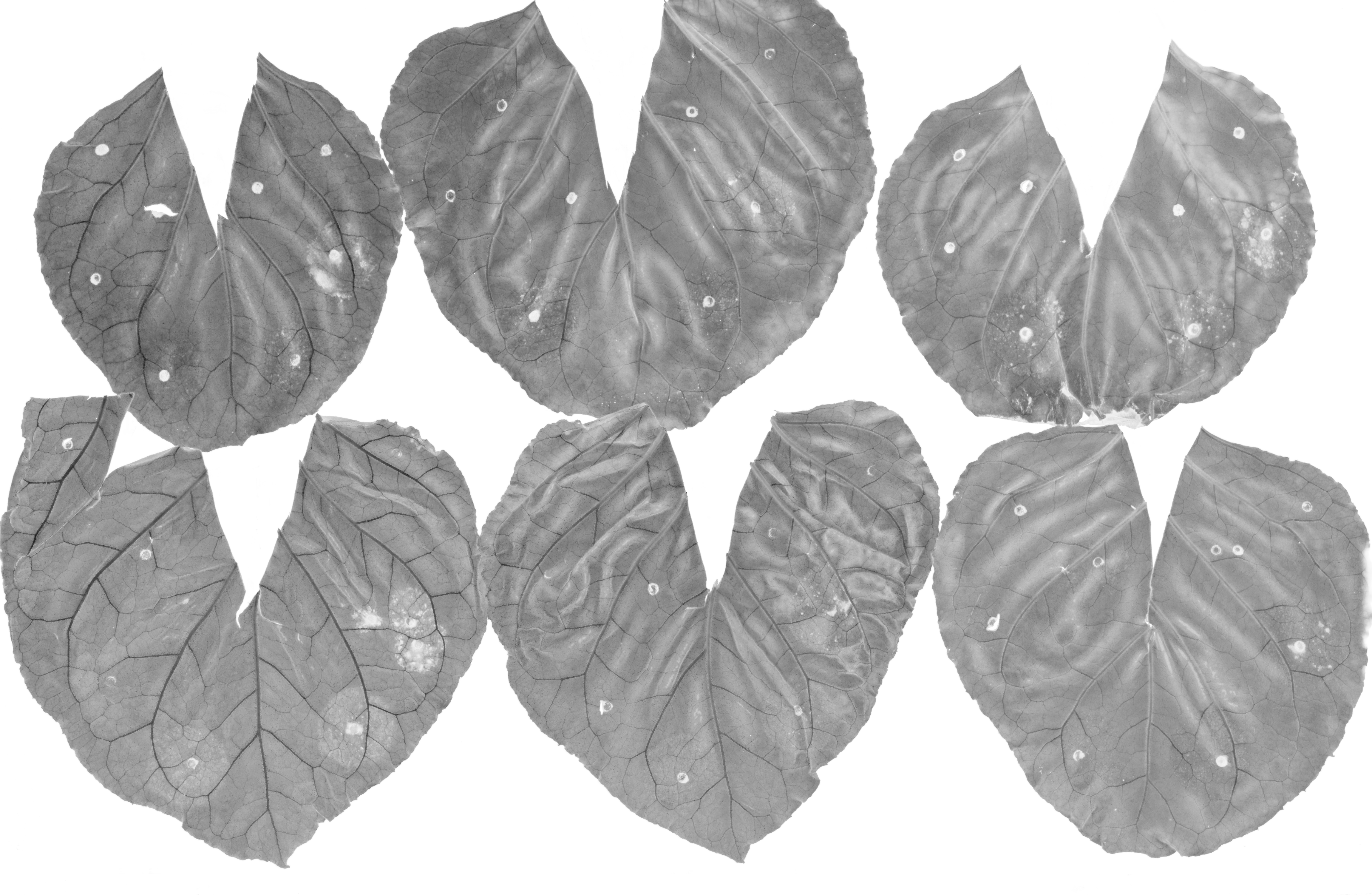

Supplement: Supplementary_files_and_raw_images [file 772428_file02.zip › Supplementary_files/Figure_4/Panel_C/Stb6i447_and_avrs_3-[Cy5].tif]

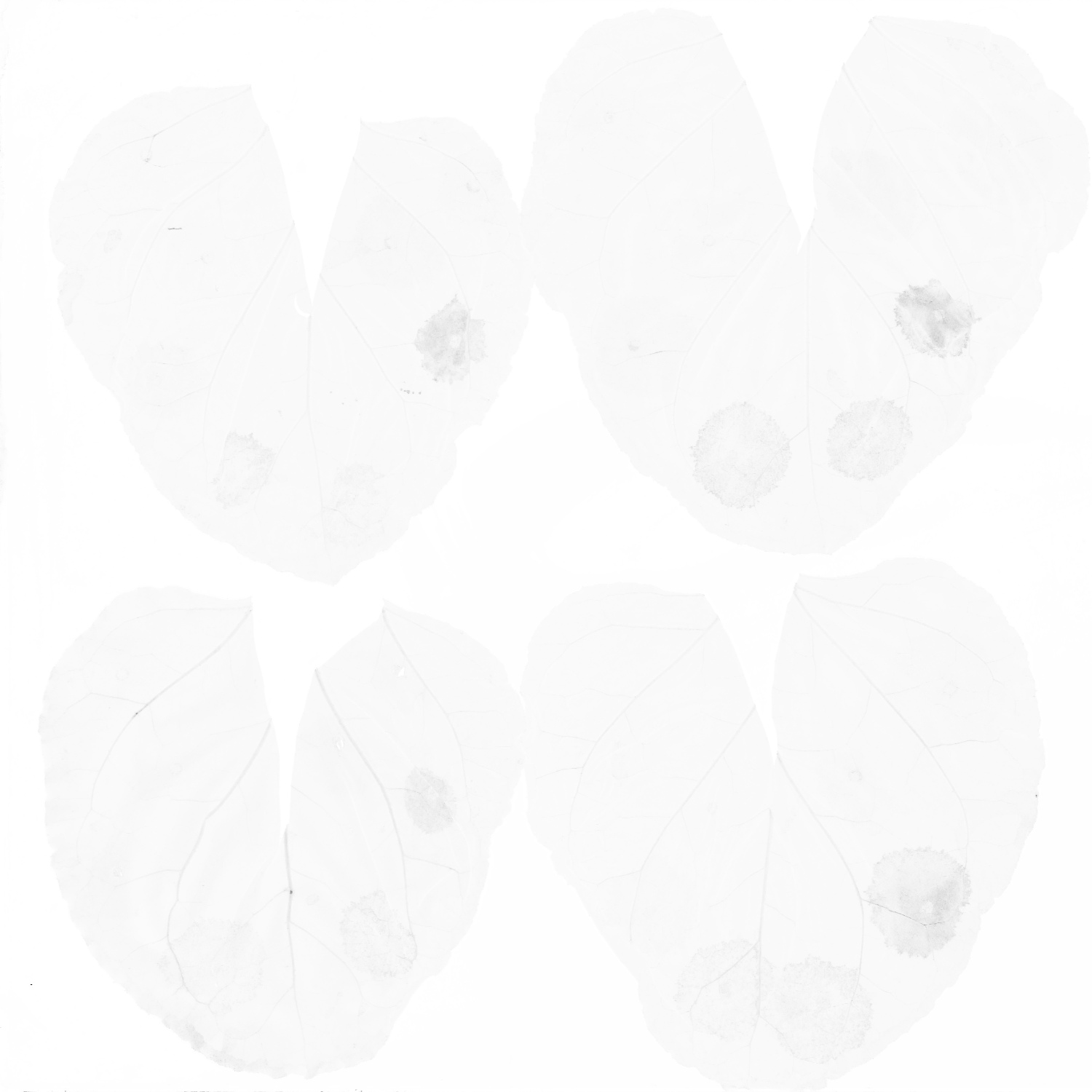

Supplement: Supplementary_files_and_raw_images [file 772428_file02.zip › Supplementary_files/Figure_4/Panel_C/Stb6I447N_and_avrs_1_cy2-[Cy2].tif]

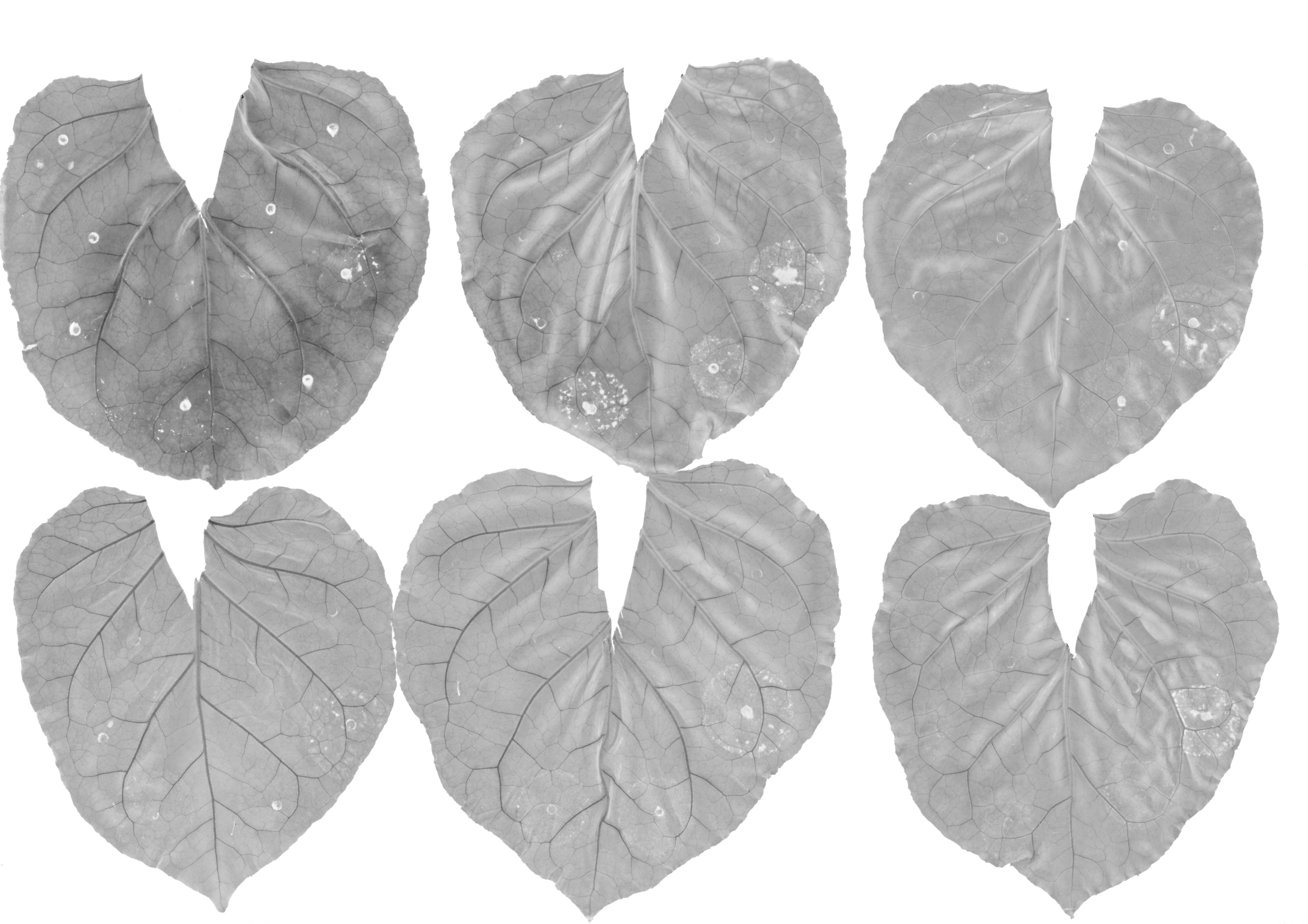

Supplement: Supplementary_files_and_raw_images [file 772428_file02.zip › Supplementary_files/Figure_4/Panel_C/Stb6i447_and_avrs_2_cyt5-[Cy5].tif]

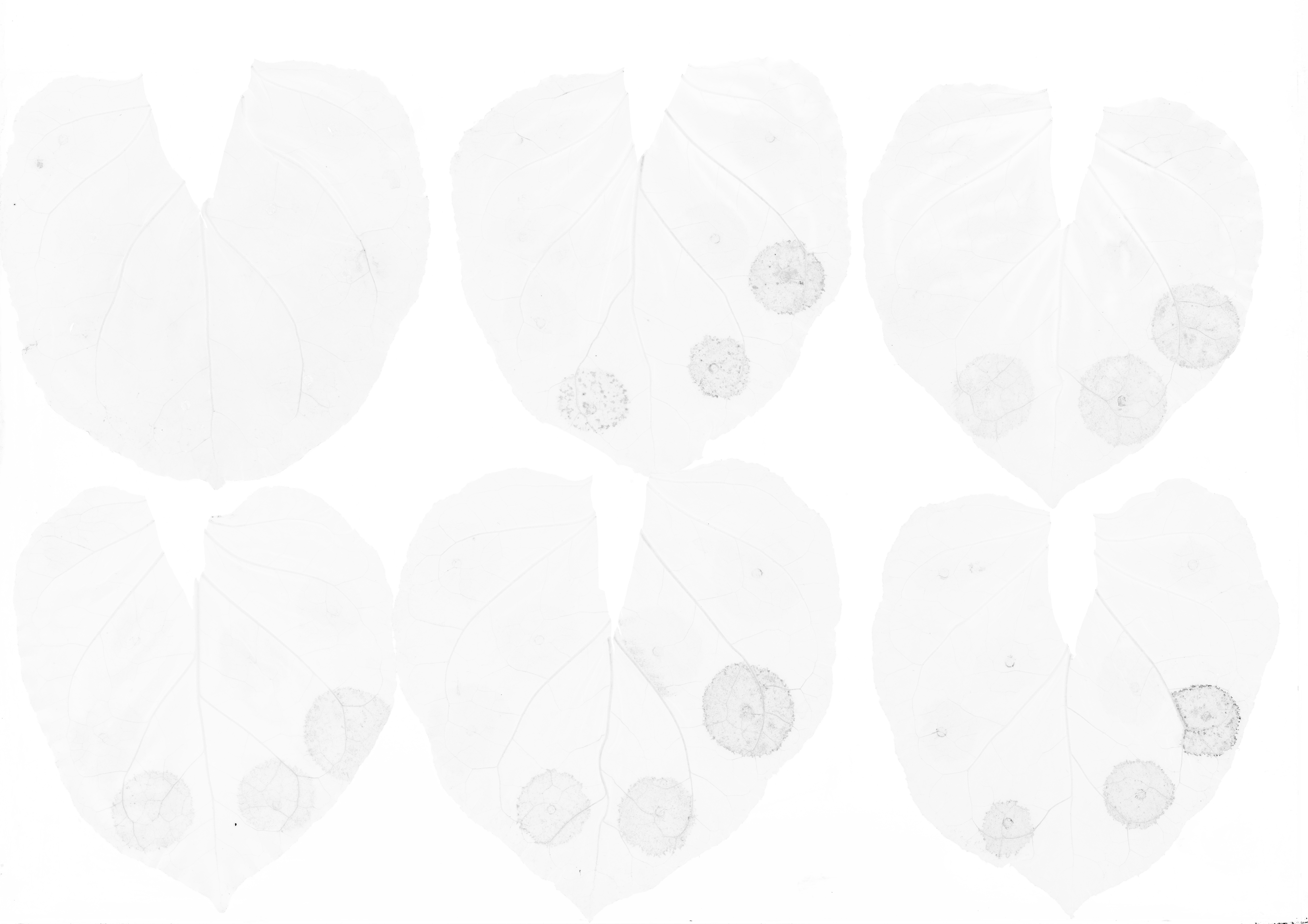

Supplement: Supplementary_files_and_raw_images [file 772428_file02.zip › Supplementary_files/Figure_4/Panel_C/Stb6I447N_and_avrs_2-[Cy2].tif]

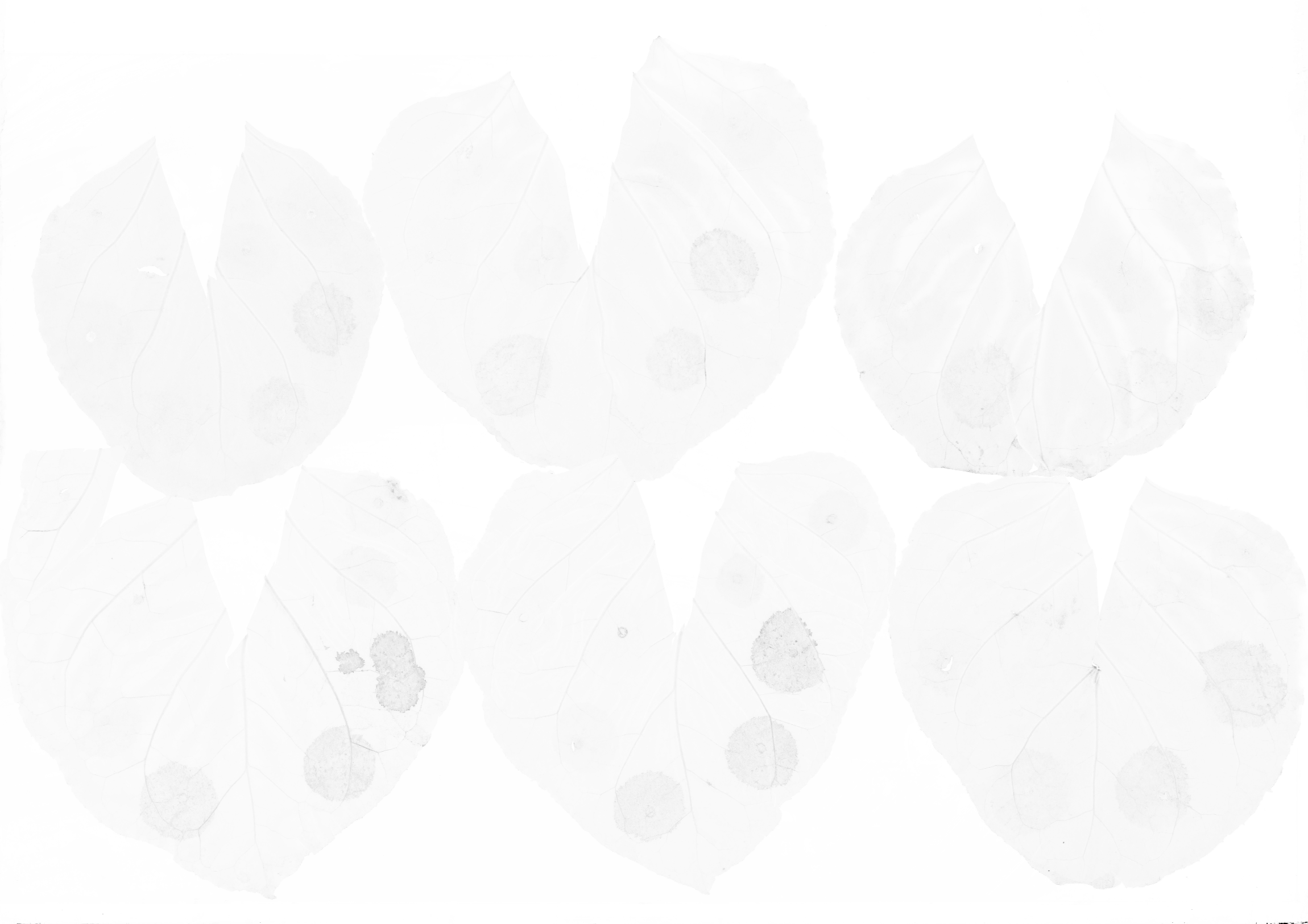

Supplement: Supplementary_files_and_raw_images [file 772428_file02.zip › Supplementary_files/Figure_4/Panel_C/Stb6I447N_and_avrs_3-[Cy2].tif]
